# Nonlinear public goods promote the evolution of lower relatedness

**DOI:** 10.64898/2026.12.09.772697

**Authors:** Marco Archetti

## Abstract

Cooperation is thought to depend on relatedness, and once it has evolved, selection is expected to maintain the relatedness that supports it. Yet many groups are less related than they could be: social insect queens mate with many males, and groups of microbes are often founded by several lineages. Here I show that cooperation itself can favour the evolution of lower relatedness. The benefit of most public goods, from enzymes secreted by microbes to the collective tasks of insect colonies, depends nonlinearly on the number of producers. I let relatedness evolve, through the number of individuals that found a group, together with the production of such a good by genetically distinct producers and non-producers. As in any groups formed at random, the two types coexist stably only where the expected benefit of a group is concave, each additional producer adding less than the previous one. There, adding a founder pays: it brings each group closer to the population average, which under concavity raises the expected benefit. In sexual populations, more founders are therefore favoured at almost every stable mixture. In families, where the mother contributes half of every member’s genes, additional mates are favoured for goods with diminishing returns, and for threshold goods when production is cheap; in asexual populations, lower relatedness is favoured only when the good is harmful in excess. A cost for each additional founder stops the decline at an intermediate level; without it, in large groups, relatedness falls until cooperation collapses: an evolutionary suicide. The relatedness of a group can thus be eroded by the very cooperation it sustains.

**Significance:** Relatedness is regarded as the basis of cooperation, and selection is expected to maintain it once cooperation has evolved. Yet social insect queens mate with many males, and groups of microbes are often founded by several lineages. I show that cooperation itself can favour such lower relatedness. For nonlinear public goods made by genetically distinct producers and non-producers, the two types coexist only where each additional producer adds less than the previous one. There, groups with more founders, whose composition is closer to the average, do better, so relatedness declines: to an intermediate level if additional founders are costly, or in large groups until cooperation collapses. Relatedness can thus be a consequence of cooperation, not only its cause.

## Introduction

Relatedness is regarded as the glue of cooperation. Eusociality in the Hymenoptera arose only in lineages whose queens mated once (Hughes et al. 2008; Boomsma 2007, 2009), and obligate multicellularity arose only where groups develop clonally (Fisher et al. 2013). It seems to follow that once cooperation has evolved, selection should maintain, or even increase, the relatedness that supports it. Models of how population structure evolves have made this expectation explicit: smaller founding groups, which raise relatedness, are favoured because they reduce selection for selfish behaviour, and this has been proposed as a general trend in the evolution of population structure (Powers et al. 2011).

Yet relatedness often falls after cooperation is established. Multiple mating by queens is rare in the social Hymenoptera, but it is a derived trait, and in a few lineages it is extreme: honeybee queens have on average more than ten effective mates, and queens of leafcutter and harvester ants several (Strassmann 2001; Hughes et al. 2008). In cooperatively breeding birds and mammals, groups often include unrelated helpers (Riehl 2013). Many tumours are polyclonal (Marusyk et al. 2012), some depend on cooperation between clones (Cleary et al. 2014), and metastases can be seeded by clusters of cells from more than one clone (Cheung et al. 2016). Lower relatedness has a cost for cooperation, so it is usually explained by a separate benefit that outweighs that cost. In social insects the benefit is thought to be genetic diversity, which improves resistance to parasites (Baer & Schmid-Hempel 1999; Brown & Schmid-Hempel 2003), division of labour (Gove et al. 2009), nest thermoregulation (Jones et al. 2004) and colony productivity (Mattila & Seeley 2007). Alternatively, lower relatedness among workers can reduce conflict over male production, because it favours worker policing (Ratnieks 1988; Wenseleers & Ratnieks 2006). More generally, dispersal lowers relatedness but is favoured because it relieves competition between relatives (Hamilton & May 1977; Taylor 1992).

Two outcomes need to be distinguished. In the first, assortment rises from low levels but stops short of its maximum: selection favours fewer founders or less dispersal only up to a point. In the second, high relatedness is itself unstable: in a population of clonal groups or singly mated queens, a mutant that adds a founder or a mate spreads, and relatedness falls. The first, which I call the weak form, would refine the view that relatedness supports cooperation: selection would still favour high relatedness, only not the highest. The second, the strong form, would contradict that view, because it implies that cooperation, once established, can select against the relatedness that is thought to support it.

Neither outcome has been shown to follow from the public good itself. Models that let assortment evolve have found that it rises. Selection favours smaller founding groups (Powers et al. 2011), or higher assortment for as long as cooperators and non-cooperators coexist, after which selection on assortment stops rather than reversing (Tudge et al. 2015). Only complete or zero assortment is stable when assortativity is chosen collectively (Nax & Rigos 2016), and clumping and public good production rise together (Biernaskie & West 2015). When dispersal and cooperation evolve jointly, cooperation is accompanied by lower dispersal (Le Galliard et al. 2005; Purcell et al. 2012), or the population splits into cooperators that stay and defectors that disperse, so that cooperators keep high relatedness (Hochberg et al. 2008; Parvinen 2013; Mullon et al. 2018). The second outcome has been found through other mechanisms: kin competition (Hamilton & May 1977), escape from cheats (Taylor et al. 2013), conflict over male production (Ratnieks 1988), or a benefit of genetic diversity built into colony fitness (Gove et al. 2009; Nonacs 2017).

The argument closest to the present one is that more founders (in social insects, more mates) reduce the variance among groups, which pays when group fitness is a concave function of group composition. It was first made for social insects, where mating with more males reduces the variance among colonies in the production of diploid males (Page 1980; Crozier & Page 1985) and later extended to any colony task with a performance threshold: multiple mating is favoured if the average colony exceeds the threshold, and single mating if it falls short (Rueppell et al. 2008). In a simulation of nests with a single helping offspring, alleles for more mates spread while helping was rare, but not once it was common (Nonacs 2011). In these models, however, the composition of the average colony is given rather than evolving, so which way selection acts depends on where it is assumed to lie.

The question was posed by Matessi & Karlin (1986), who asked in which direction relatedness should evolve if it could be modified genetically, and disputed the expectation that selection should always restrict altruism to the closest relatives. In groups of siblings joined by unrelated intruders, they showed that altruism with a strongly concave benefit can reach fixation most easily at an intermediate proportion of intruders, and tentatively predicted that such traits should be associated with intermediate relatedness. Their argument compares the conditions for the fixation of altruism between group structures: it does not follow selection on a trait that changes the structure, and it concerns the fixation of altruism, not populations in which producers and non-producers coexist. Brocchieri (1992), in an unpublished thesis, found both outcomes in a model of groups formed by siblings and immigrants: when the efficiency of altruism declined with the number of altruists, relatedness evolved to intermediate levels and could fall from its maximum.

Apart from Matessi & Karlin (1986) and Brocchieri (1992), these explanations assume that the public good itself favours higher relatedness, or leave its effect undetermined. Higher relatedness does indeed favour cooperation when benefits are linear, so that every act of cooperation adds the same amount. Most public goods, however, are nonlinear: their benefit requires a minimum number of producers, levels off, or becomes harmful in excess (Foster 2004; Archetti & Scheuring 2012; Archetti & Pienta 2019). For such goods, as I have recently shown (Archetti 2026a), assortment can hinder cooperation, under an exact condition: even when every additional producer increases the benefit, higher relatedness can reduce cooperation when groups are founded by a few individuals (or colonies are founded by a queen with few mates). This suggests a hypothesis, which does not follow from that result and which I test here: if higher relatedness can reduce cooperation, a trait that lowers relatedness might be favoured by the public good alone.

Here I ask whether a nonlinear public good can, by itself, favour lower relatedness, and in particular whether it produces the strong form: whether the highest relatedness available can be unstable once cooperation is established. I let the number of individuals that found a group evolve together with cooperation, and ask in which direction it evolves, how far, and what happens to cooperation as it does, in sexual and in asexual populations. I use the number of founders because it is the simplest heritable trait that sets relatedness: two members of a group founded by f individuals descend from the same founder with probability 1/f, so fewer founders means higher relatedness. It corresponds to the number of mates of a queen, the number of foundresses of a nest, and the number of cells or lineages that seed a microbial colony or a tumour. I assume that production is fixed by genotype, as when non-producers are mutants that have lost the ability to produce; where each individual can instead adjust its own production, the composition of groups does not depend on relatedness, and the number of founders is neutral. In asexual populations, lower relatedness is favoured only when the good is harmful in excess. In sexual populations, in groups whose founders contribute equally, lower relatedness spreads at almost every stable mixture of producers and non-producers, until a cost of additional founders stops it or even, in large groups, until cooperation itself collapses. In families, where the mother contributes half of the genes of every member, more mates are favoured for some goods and costs and not for others, under a condition that I give exactly.

## Results

### Rationale

The analysis has five steps. First, I compute the expected benefit of a group as a function of the frequency of producers in the population and of the number of founders, which sets relatedness; together they determine how producers are distributed among groups. Second, I ask when a rare mutant that founds its groups with a different number of individuals can invade. Because the two traits are inherited independently, an individual carrying the mutant is a producer as often as any other, so this depends only on how the mutant changes the expected benefit. Third, I compare this condition with the condition for producers and non-producers to coexist stably, and show that the two are almost the same, so that the evolution of cooperation itself decides the direction of selection on group founding. Fourth, I follow how far relatedness falls when the number of founders keeps evolving, and check the outcome with stochastic simulations. Fifth, I ask how far these conclusions extend: to families, in which the mother contributes more than any other founder, with exact models of haploids and haplodiploids and any linkage between the two traits; to individuals that can adjust their own production; and to asexual populations.

### Model

Individuals interact in groups of *n*. Producers pay a cost *c* and every member of a group with *j* producers receives a benefit b(*j*); in large groups the benefit is a function φ(*u*) of the fraction *u* of producers. Groups are founded by *f* individuals drawn at random from the population, and their members descend from the founders in equal expected shares, so that the relatedness between two group members, the probability that they descend from the same founder, is 1/f . The number of founders is set by a heritable trait. Individuals are producers or non-producers by genotype. The output of a group per founder is assumed not to depend on *f* except through the public good; this holds exactly when a mother founds a group with the help of *f* mates and all group members are her offspring, as in social insects. I first treat the trait that sets *f* as rare and unlinked to the producer trait, and then check the results with exact two-locus models of haploid and haplodiploid mothers with *f* mates, and with asexual lineages. Proofs and numerical methods are in Materials and Methods.

The life cycle has three stages. Groups are founded; members interact, producers paying the cost and every member receiving the benefit of its group; and offspring, in proportion to their fitness, enter a common pool from which the next groups are founded. Because all offspring compete in the same pool, there is no competition among relatives. Two traits evolve: production of the good, and the number of founders. I use the model in three ways. For a given number of founders, it gives the frequency at which producers and non-producers coexist stably. At that mixture, it gives the fate of a rare mutant that founds its groups with a different number of individuals. And repeating these two steps gives the path of the number of founders, and of cooperation, over evolutionary time. In short, relatedness is set by one heritable number, f, and the question is in which direction selection moves it (Fig. 1A). The next section shows that the answer depends on the curvature of the benefit.

**Fig. 1.**
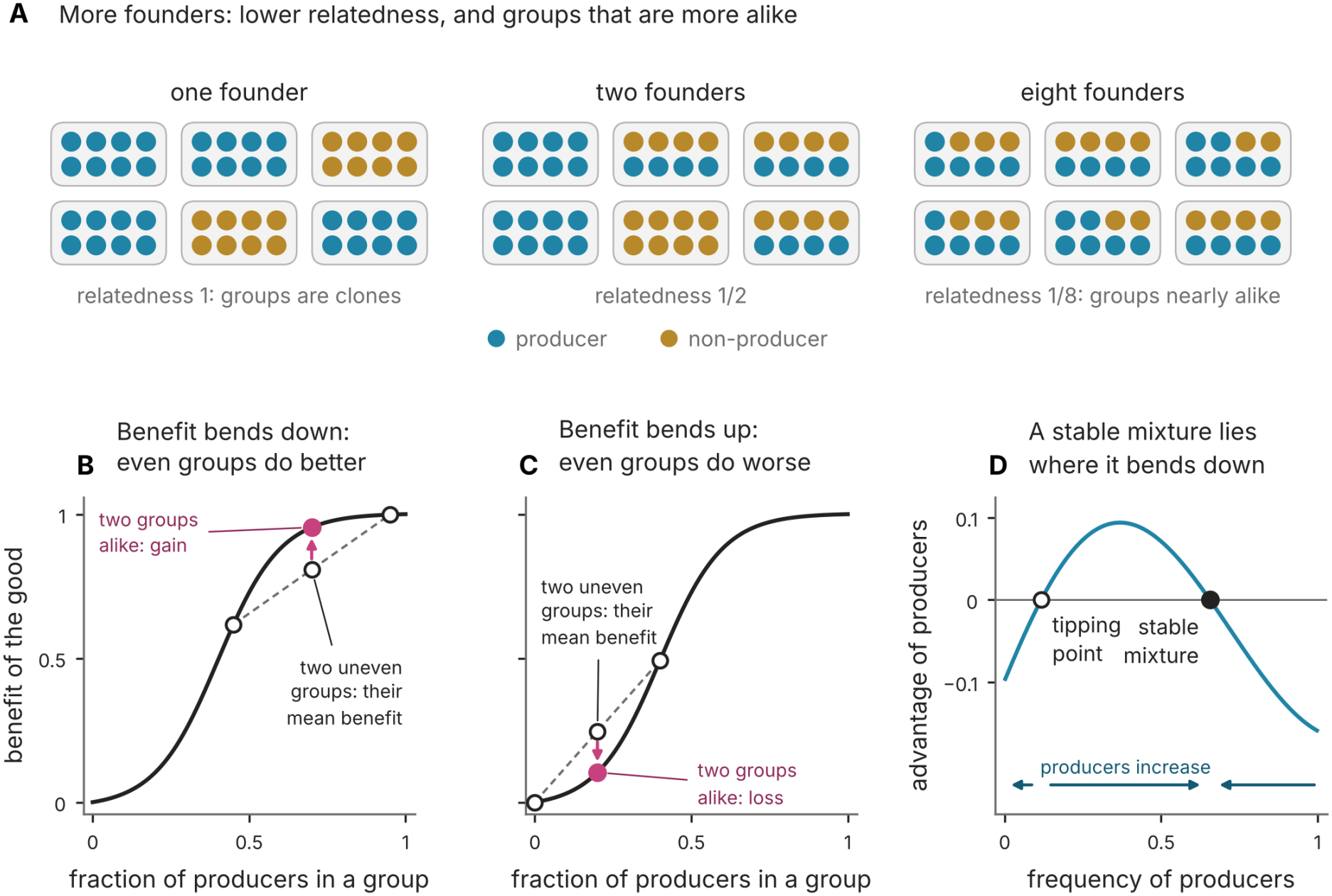
The argument in pictures. (A) Groups of eight founded by one, two or eight individuals, in a population with about 60% of producers (schematic). With one founder every group is a clone; with more founders relatedness is lower and groups are more alike. (B) Where the benefit bends down (is concave), two groups with the same fraction of producers obtain more than two groups that differ and have the same mean: making groups more alike is a gain. (C) Where the benefit bends up (is convex), it is a loss. (D) The advantage of producers over non-producers against their frequency (six founders, cost 0.17). Producers and non-producers coexist stably where the advantage falls through zero (filled circle); where it rises through zero there is a tipping point (open circle), below which producers are lost. The advantage is the slope of the expected benefit minus the cost, so it falls where the expected benefit bends down: a stable mixture lies where groups that are more alike do better. Benefit in B–D: logistic, slope 10, threshold 0.4.

### Selection on group formation depends on the curvature of the benefit

The first step is the expected benefit. A group founded by f individuals drawn at random from the whole population contains K producing founders, where K follows a binomial distribution with f trials and probability x, the frequency of producers in the population; in a large group the fraction of producers is then K/f, and the benefit is φ(K/f). The benefit function φ gives the benefit of a group with a given fraction of producers; averaging it over the distribution of K gives the expected benefit, B_f_(x) = Σ_k_ φ(k/f) b_k,f_(x), where b_k,f_(x) is the binomial probability of k producers among f founders (Fig. 2B). This average is known as the Bernstein polynomial of degree f of φ (Lemma 1), and its properties are what make the following results exact. The number of founders changes how producers are spread among groups, but not their average fraction: whatever f, each founder is a producer with probability x, so the expected fraction of producers in a group is x (Fig. 2A). For the same reason, a rare mutant that founds its groups with g instead of f individuals is a producer, and pays the cost, as often as a resident. Its fitness differs from a resident’s only through the benefit of the groups it founds, so the mutant spreads if and only if B_g_(x) > B_f_(x) at the current frequency of producers (Lemma 2).

**Fig. 2.**
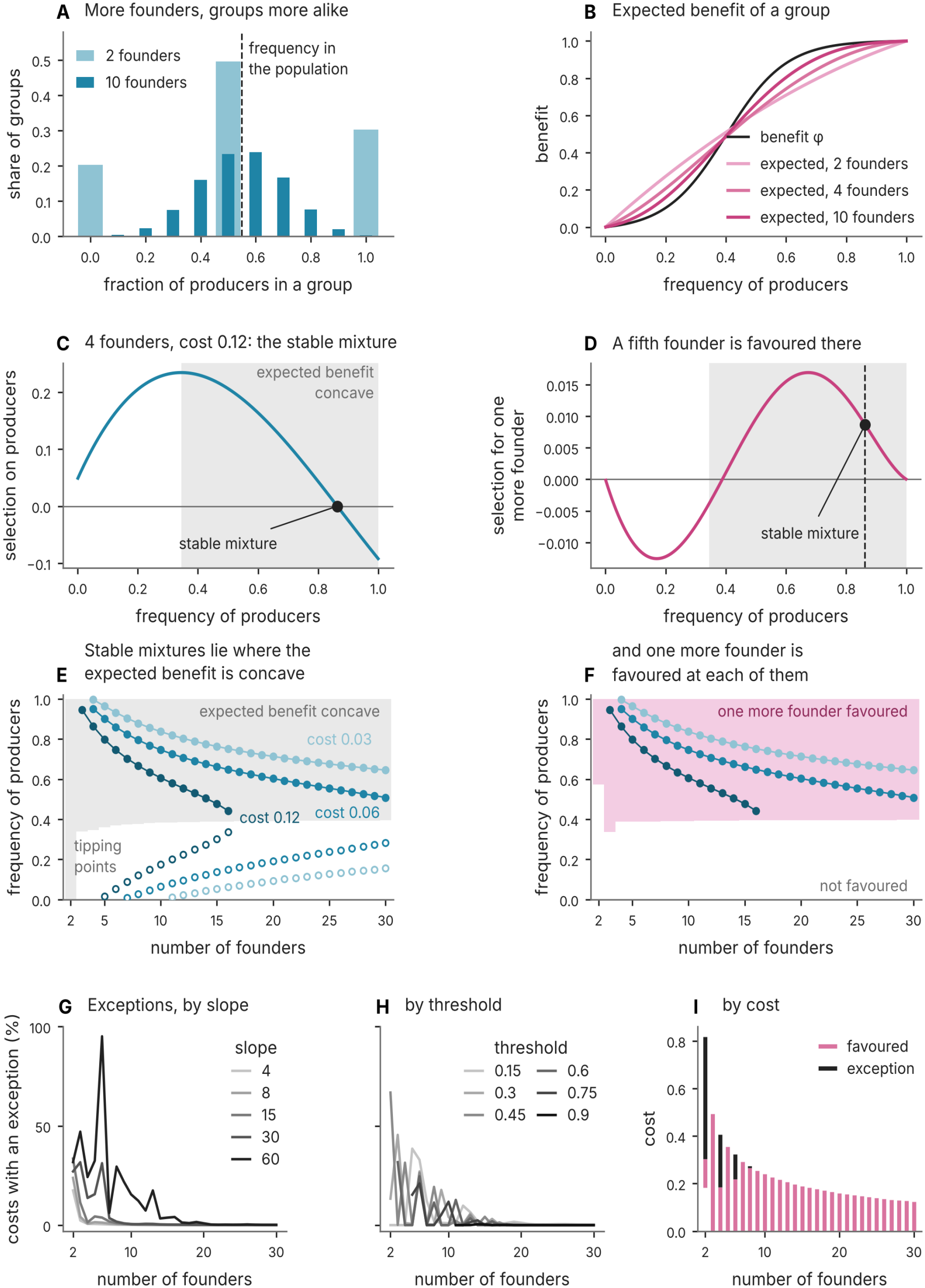
The curvature argument and its exceptions. (A) Composition of groups founded by 2 or 10 individuals when the frequency of producers in the population is 0.55: with more founders, groups are more alike. (B) A logistic benefit (slope 10, threshold 0.4) and its Bernstein polynomials, the expected benefit, for 2, 4 and 10 founders. (C) Selection on producers with 4 founders and cost 0.12: the stable mixture lies where B_4_ is concave (shaded). (D) Selection for one more founder, B_5_ − B_4_: it is positive at the stable mixture (dashed line). (E) The same benefit with 2 to 30 founders and costs of 0.03, 0.06 and 0.12: the stable mixtures (filled circles) all lie where the expected benefit is concave (shaded), the tipping points (open circles) where it is convex. (F) The same stable mixtures on the region in which one more founder is favoured (shaded): all 68 lie in it. (G–I) Where exceptions occur. Share of the range of costs with a stable mixture at which one more founder is not favoured, in large groups with logistic benefits, by number of founders: (G) by slope of the threshold, averaged over thresholds 0.15–0.9; (H) by threshold, averaged over slopes 4–60. (I) Stable mixtures for slope 30 and threshold 0.45, by number of founders and cost: exceptions (black) occur only with few founders and near the highest cost at which producers persist.

Adding a founder narrows the distribution of group compositions: the fraction of producers in a group has variance x(1 − x)/f, so with more founders groups are closer to the population frequency and more like each other (Fig. 2A). By Jensen’s inequality, this raises the expected benefit where φ is concave and lowers it where φ is convex (Fig. 1B, C). The exact change is a weighted average of the curvature of φ around the current frequency of producers (Proposition 1; Aramă 1957). For goods with diminishing returns, one more founder is therefore favoured at any frequency of producers (Corollary 1). For goods with both convex and concave parts, such as thresholds, the sign depends on where the population lies (Fig. 2D): on its own, the curvature argument predicts either direction. What decides it is where cooperation itself places the population, the subject of the next section.

### Stable cooperation selects for lower relatedness

The direction is set by the evolution of cooperation itself. At a mixture of producers and non-producers, the advantage of producers is the slope of the expected benefit, B_f_′(x)/f, minus the cost (Lemma 1). The mixture is stable only if this advantage falls as producers become more common, that is, only where the slope of B_f_ decreases: where B_f_ is concave (Fig. 1D; Fig. 2C, shaded). Where B_f_ is convex, a small increase in producers would increase their advantage, and the mixture would be unstable. The condition for one more founder to be favoured involves almost the same curvature, measured at points less than 2/f apart (Theorem 1). At a stable mixture, therefore, one more founder is favoured and one fewer is disfavoured, unless the curvature there is close to zero (Fig. 2D). The same holds as the number of founders and the cost vary: for the benefit of Fig. 2B, with 2 to 30 founders and three costs, all 68 stable mixtures lie where the expected benefit is concave, and one more founder is favoured at each of them; all 56 tipping points lie where it is convex (Fig. 2E, F). In the terms of Rueppell et al. (2008), who considered social insect colonies, the evolution of cooperation itself places the average group on the side of the threshold where more founders pay. The stability of cooperation and the advantage of lower relatedness are thus two consequences of the same curvature; the exceptions are where that curvature is weak.

Exceptions need weak curvature at the stable mixture. This happens near the highest cost at which producers persist, where the mixture sits close to the inflection of the benefit, or with few founders and a steep threshold, where adding a founder changes which producer fractions a group can reach. With 2 founders and a threshold between one third and one half, for example, one producing founder in two reaches the threshold, but one in three does not. In large groups with logistic benefits, exceptions cover on average 27% of the range of costs with a stable mixture when there are 2 founders, 3% with 10 and 0.1% with 30. They are more common with steeper thresholds and vary irregularly with the number of founders, because they depend on where the threshold falls relative to the attainable fractions *k*/*f* (Fig. 2G–I): with the steepest threshold examined (slope 60), they cover most of the cost range at some small numbers of founders (95% with 6), but less than 1% from 20 founders on. In groups of 10 or 20, where the sampling of members smooths the threshold, one more founder was favoured at 2,547 of 2,553 stable mixtures. The argument is not limited to large groups: in a group of any size the condition for stability involves the same curvature, that of the benefit expected in a group of that size, together with a term for the effect of a producer on its own group, and the same bound holds (Theorem 2). Exceptions are therefore confined to weak curvature, or to steep thresholds with few founders, and they become rare as the number of founders grows. The next section asks how far relatedness then falls.

### How far relatedness falls: an intermediate level, or collapse

If more founders are favoured at every stable mixture, relatedness keeps falling until something stops it. Two things can. A cost per extra founder or mate stops the fall where the gain from evening out groups, which shrinks roughly as 1/*f*², no longer pays for it. In large groups this end point lies close to the largest number of founders at which producers can persist at all (median 89% of it across the cases examined). The cheaper an additional founder, the closer the end point is to that number (Fig. 3C, D): in five examples it lay at 63–96% of it with a cost of 0.001 per founder, and producers were lost when the cost per founder was below about 0.0002–0.001, depending on the good.

**Fig. 3.**
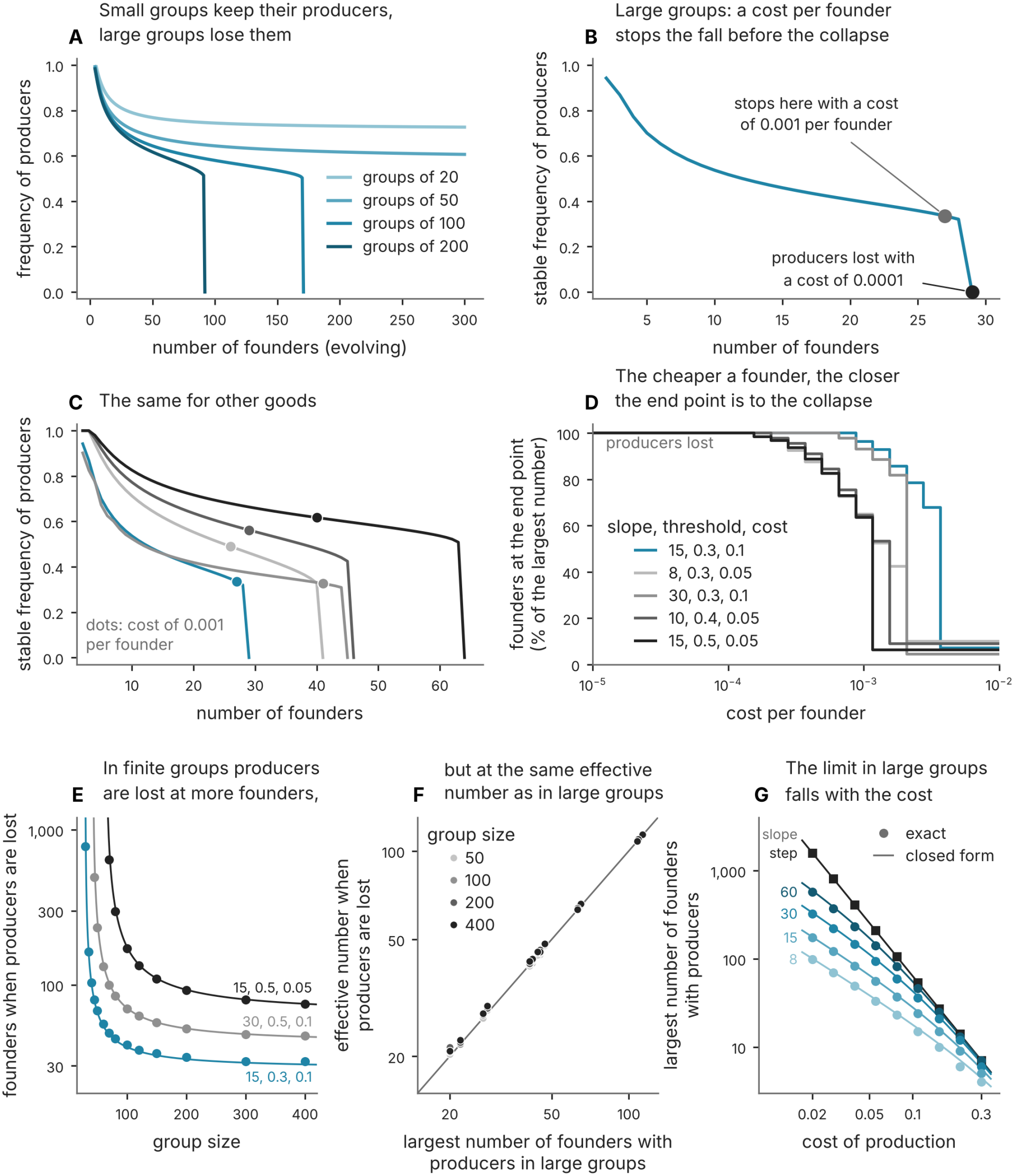
How far relatedness falls. (A) Producer frequency at the stable mixture as the number of founders evolves, with no cost per founder, for groups of 20, 50, 100 and 200 (logistic benefit, slope 15, threshold 0.5, cost 0.05); walks start at the first number of founders at which producers and non-producers coexist. (B) Large groups (slope 15, threshold 0.3, cost 0.1): stable producer frequency against the number of founders, with the end points reached under two costs per founder. (C) The same for four other logistic benefits (slope, threshold and cost as in the key of D); dots mark the end point with a cost of 0.001 per founder. (D) Number of founders at the end point, as a percentage of the largest number of founders with producers, against the cost per founder; at 100% producers are lost. (E) Finite groups: number of founders at which producers were lost, against group size, for three benefits (slope, threshold, cost). Lines: the number of founders at which the effective number, 1/[1/*f* + (1 − 1/*f*)/(*n* − 1)], equals the limit in large groups plus one half. (F) Effective number at the moment producers were lost against the limit in large groups, in 62 collapses among 72 combinations of slope (10, 15, 30), threshold (0.3, 0.4, 0.5), cost (0.05, 0.1) and group size (50, 100, 200, 400); the line is equality. (G) The limit in large groups against the cost of production, exact (symbols) and from the closed forms (lines; Materials and Methods), for a step benefit and for logistic benefits, threshold 0.5.

Without such a cost, the outcome depends on group size (Fig. 3A). In small groups a producer affects the benefit of its own group, so producers persist even when groups are formed at random: with groups of 20, they remain at a frequency of 0.73 with 300 founders. In large groups producers persist only through relatedness, and selection removes the relatedness: with groups of 100 or 200, the number of founders rises until the stable mixture disappears and producers are lost. Selection for one more founder does not weaken into an exception as the tipping point approaches: along the paths to collapse of 36 logistic benefits in large groups it was positive at 5,018 of 5,030 steps, and at the last step before the stable mixture disappears in 35 of 36 (Methods). Where the collapse occurs can be predicted. In large groups the number of founders plays the role of group size in a well-mixed threshold game, so the largest number of founders with producers is set by the envelope of the Bernstein basis (Mabry & Ábrego 2004; Archetti 2026b): for a sharp threshold it is about 1/(2π*c*²*h*(1 − *h*)), within 1% of the exact value (Fig. 3G; Methods). In groups of *n*, founders and group size combine into an effective number of independent contributors, 1/[1/*f* + (1 − 1/*f*)/(*n* − 1)]. In all 17 collapses, producers were lost when this number reached the large-group limit: in Fig. 3A, at 171 founders in groups of 100 and at 92 in groups of 200, both an effective number of 63, the limit in large groups. In a wider scan of slopes, thresholds, costs and group sizes, producers were lost in 62 of 72 combinations, always at an effective number between 0.7 below and 1.7 above the limit in large groups (Fig. 3E, F); in the other 10 the groups were too small to reach it. Because the effective number cannot exceed *n* − 1, only groups larger than that limit can lose their producers, which is why the collapse occurred only from groups of about 40–100 upward. Once producers are lost their absence is stable for as long as groups have many founders, because a rare producer then hardly changes the benefit of its own group. Selection on how groups form thus pushes cooperation over its tipping point. With a small cost per founder the fall can stop just before the tipping point (Fig. 3B), leaving cooperation near the edge of collapse.

Where producers are fixed at low numbers of founders, selection on the number of founders is neutral. The number of founders then changes by drift until producers and non-producers coexist, and from there selection lowers relatedness further. Selection thus lowers relatedness from almost any starting point at which producers and non-producers coexist (the exceptions are those of the previous section), and it stops only at a cost per founder or at the collapse of cooperation.

The fall in relatedness does not serve the group. A mutant with one more founder gains because its own groups are more alike at the current frequency of producers; but as it spreads, the stable frequency of producers falls, and with it the benefit that everyone receives. For goods whose benefit never decreases with the number of producers, mean fitness at the stable mixture fell with every additional founder: in all 2,182 steps examined for threshold and saturating benefits in large groups, including the 2,123 at which the additional founder was favoured. The reason is general. At a stable mixture, more producers would raise the mean benefit f times faster than the mean cost, so there are too few producers for the good of the group, and the gain that drives the mutant is outweighed by the fall in producers that follows its spread unless that fall is very small (Proposition 6). It is not a rule without exceptions: with other smooth benefits mean fitness also fell at every step (655 of 655), but with benefits that have sharp corners or several thresholds it did not fall at 76 of the 7,173 steps at which the additional founder was favoured. In the example of Fig. 3B, the mean payoff (benefit minus cost) falls from 0.90 with 2 founders to 0.52 with 28, and to 0 when producers are lost. Only for goods harmful in excess did more founders sometimes raise mean fitness (783 of 1,796 steps), because groups with fewer producers then avoid overproduction. The evolution of lower relatedness is therefore a tragedy of the commons in the way groups form: each step is favoured, and with few exceptions each leaves the population worse off. For goods whose benefit never decreases, whatever the path, mean fitness is never higher than in clonal groups of producers, and it is lowest once producers are lost.

Stochastic simulations of finite populations, in which both traits mutate and recombine freely, gave the same outcomes (Fig. 4). Starting from 5 founders, the mean number of founders rose in every replicate. In large groups producers were lost when it reached 25–27, close to the largest number of founders with producers in the deterministic model (28), and in groups of 100 when it reached 40 (deterministic prediction 41). In groups of 20 the number of founders kept rising, past 60, while producers remained at a frequency of 0.45. With a cost of 0.002 per founder, the number of founders settled at 23 and producers at 0.39, as in the deterministic model (23 and 0.38). The simulations also showed something the deterministic model cannot. After a collapse the number of founders is neutral and drifts, and in one of the three replicates in large groups it drifted low enough for producers to reappear, 3,700 generations after their loss; selection then raised the number of founders again and producers were lost a second time 1,400 generations later. The suicide of cooperation can therefore recur.

**Fig. 4.**
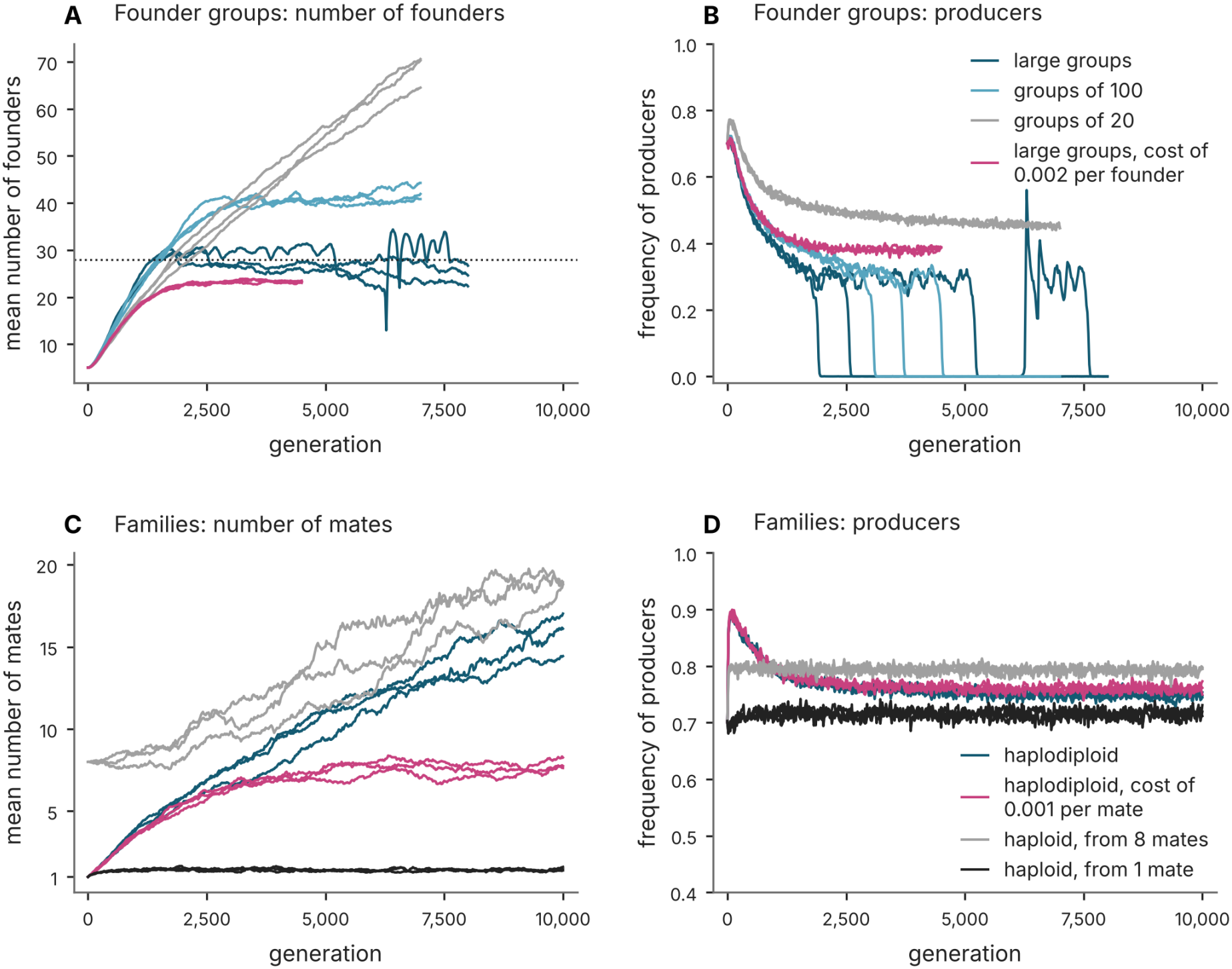
Stochastic simulations. (A) Mean number of founders and (B) frequency of producers in populations of 50,000 individuals in which the number of founders and production mutate and recombine freely (logistic benefit, slope 15, threshold 0.3, cost 0.1; three replicates of each case). Large groups (dark blue): producers are lost near the deterministic limit of 28 founders (dotted line); in one replicate they reappear and are lost again. Groups of 100 (light blue): producers are lost near 40 founders. Groups of 20 (grey): producers persist while the number of founders keeps rising. Large groups with a cost of 0.002 per founder (pink): the number of founders settles at an intermediate level and producers persist. (C) Mean number of mates and (D) frequency of producers in simulations of families, with 20,000 mothers (logistic benefit, slope 15; three replicates of each case). Haplodiploids starting from single mating (threshold 0.3, cost 0.3), without a cost of mating (dark blue) and with a cost of 0.001 per mate (pink). Haploid mothers with a threshold (0.35) and a cost (0.7) at which a second mate is not favoured, starting from one mate (black) and from eight (grey).

These conclusions hold for groups whose founders contribute equally, for production fixed by genotype and for sexual reproduction. The next three sections take up families, individuals that can adjust their production, and asexual populations.

### Families: more mates are favoured for some goods and not for others

Many groups are families: their members are the offspring of one mother and of her f mates. Mating number then changes only who is in the group, so the assumption that the output of a group does not depend on the number of founders holds exactly. But the mother is not one founder among others: she contributes half of the genes of every offspring. In haploids, families therefore form two clusters, those of producing and those of non-producing mothers, and additional mates narrow each cluster without bringing the two together (Fig. 5A). The condition for producers and non-producers to coexist stably is then the sum of two terms: the curvature of the benefit between the two clusters and its curvature within each (Proposition 4). The advantage of one more mate depends only on the second. In groups whose founders contribute equally the first term is absent, which is why stability there implies that more founders are favoured. In families it carries most of the weight: the second term vanishes with one mate and never has more than one sixth of the weight of the first. The two conditions therefore no longer coincide, and stability does not imply that more mates are favoured.

**Fig. 5.**
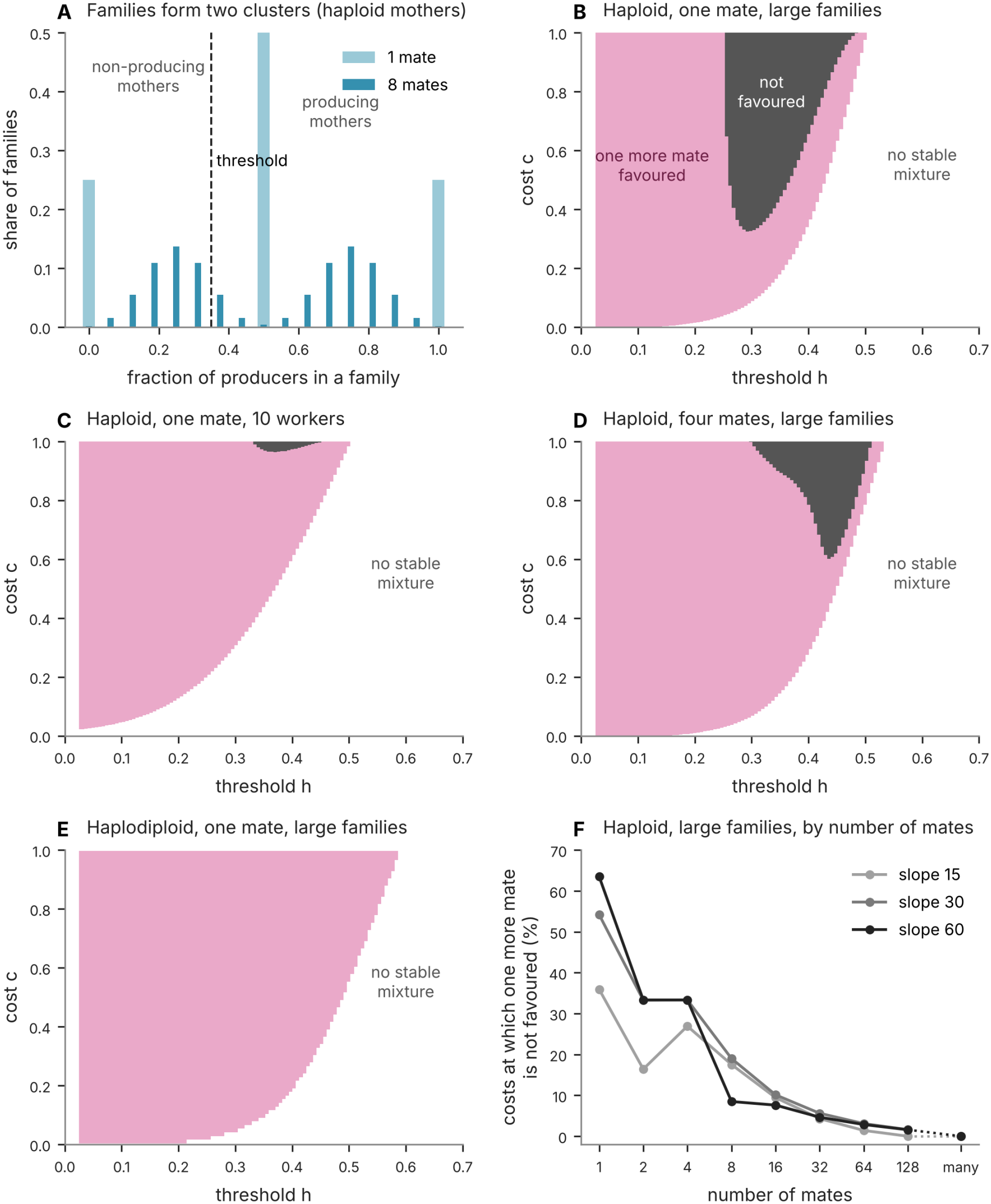
**Families**. (A) Composition of the families of haploid mothers with 1 or 8 mates when half of the population are producers: the families of non-producing and of producing mothers form two clusters, which more mates narrow but do not merge. (B–E) Stable mixtures of producers and non-producers, by threshold and cost of production (logistic benefit, slope 15; sterile workers), coloured by whether one more mate is favoured (pink) or not (dark grey): (B) haploid mothers with one mate, large families; (C) one mate, 10 workers; (D) four mates, large families; (E) haplodiploids, queens mated once, large families. (F) Haploid mothers, large families: share of the range of costs with a stable mixture in which one more mate is not favoured, by number of mates and slope of the threshold (mean over thresholds 0.15–0.9); the last point is the limit of many mates.

The condition is exact. For a haploid mother mated once, a second mate is favoured if and only if (1 − x)D_0_ + xD_1_ < 0 at the stable frequency x of producers, where D_0_ = φ(0) − 2φ(¼) + φ(½) and D_1_ = φ(½) − 2φ(¾) + φ(1) measure the curvature of the benefit in the families of non-producing and of producing mothers (Corollary 2). For goods with diminishing returns both are negative, and more mates are always favoured; goods harmful in excess behaved in the same way unless their rise was itself as steep as a threshold. For a threshold, D_1_ is negative but D_0_ is positive when the threshold falls among the families of non-producing mothers, between about one quarter and one half of the group. More mates then pay only if producers are common, that is, if production is cheap (Fig. 5B). How often this matters depends on the steepness of the threshold and on the size of the family. In large families of sterile workers, a second mate was not favoured over 36–64% of the range of costs with a stable mixture when the threshold was steep (slope 15–60), but over less than 3% when it was gentle (slope 8 or less). With 10 workers, whose sampling smooths the threshold, the share was at most 14% (Fig. 5C). With more mates the region moves to higher costs and thresholds (Fig. 5D) and shrinks: for a steep threshold (slope 30) it covered 54% of the range of costs with one mate, 33% with two or four, 10% with 16 and 2% with 128 (Fig. 5F). With many mates the conditions take a simple form (Corollary 3). The families of non-producing and of producing mothers then have fractions x/2 and ½ + x/2 of producers; the mixture is stable if the benefit rises less steeply at the second than at the first, and more mates are favoured if the benefit is concave on average at the two. For a threshold below one half this holds for costs up to about the maximum benefit of the good, and no logistic benefit examined gave an exception at lower costs.

Exact two-locus models, which follow the associations between the two genes, agree with this condition (Table 1). With 10 workers and costs up to 0.5, a mutant with more mates invaded, and one with fewer did not, in 597 of 603 cases, in haploids and haplodiploids and with any linkage. At higher costs and in larger families, haploid mothers gave the exceptions that the condition predicts, with free recombination: a mutant with one more mate invaded in 49 of 50 cases with 10 workers and in 48 of 58 with 50 workers. Haplodiploids were more robust. Their queens are diploid, so families form three clusters instead of two, and a mutant with one more mate invaded in all 148 cases with 10 or 50 workers and costs up to 0.9, and in 92 of 96 with 200 workers and steep thresholds. The exact condition for haplodiploids (Methods) gave the same picture over a wider range. For queens mated once, a second mate was favoured at all 823 stable mixtures examined, in large families and with 10 or 50 workers (Fig. 5E). With 10 or 50 workers, one more mate was favoured at every number of mates from 1 to 32, at all 4,146 stable mixtures. Exceptions arose only in large families with steep thresholds (slope 30 or 60) and queens already mated at least twice, at 138 of 995 stable mixtures, against none of 1,000 with gentler thresholds. Diploid families were similar. In an exact two-locus model with diploid mothers and fathers, in which production was additive, dominant or recessive, a mutant with one more mate invaded in all 524 cases with 10 workers and recombination, and in 399 of 419 in large families; the first-order condition predicted the outcome in every one of these cases (Methods).

**Table 1.** Invasion of mutant founder or mate numbers. Cases are resident–mutant pairs at which producers and non-producers coexist; the outcome is as predicted when a mutant with more founders or mates increases and one with fewer decreases. The family models have 10 workers and costs of at most 0.5; results for higher costs and larger families are in the text.

| Model | Benefits | Recombination | Cases | As predicted |
|---|---|---|---|---|
| Founder groups, first order (n = 10, 20) | logistic, saturating, Ricker | free | 2,553 | 2,546 |
| Haploid, mother with f mates (n = 10) | logistic, saturating, Ricker | 0, 0.05, 0.5 | 117 | 117 |
| Haploid, mother with f mates (n = 10) | logistic | 0, 0.5 | 162 | 156 |
| Haplodiploid, queen with f mates (n = 10) | logistic, saturating, Ricker | 0, 0.5 | 324 | 324 |

Invasion led to replacement. Followed for up to 300,000 generations with free recombination, the mutant with one more mate replaced the resident in 126 of the 149 cases examined in which it invaded, in the haploid, haplodiploid and diploid models, including all 109 in which the frequency of producers was below 0.96. In the other 23 producers were almost fixed, selection on mating number was correspondingly weak, and the mutant was still rising or had not changed measurably.

Stochastic simulations of families, in which mating number and production mutate and recombine freely, agreed with the exact conditions (Fig. 4C, D). In haplodiploids that started from single mating, the mean number of mates rose in every replicate, to 14–17 after 10,000 generations, and producers settled at the predicted frequency of 0.75. With a cost of 0.001 per mate the number of mates settled at 7.5–7.7, against a prediction of 7. With haploid mothers and a threshold for which a second mate is not favoured, populations that started from single mating stayed close to it (1.4 mates on average, kept above one by recurrent mutation), while populations that started with eight mates moved to more. The two states are both stable, as the condition predicts. The simulations also qualified that prediction. Where a second mate was not favoured, no larger number of mates was favoured either at 57–70% of stable mixtures; at the others a mutant with several more mates would invade, and there the simulated populations left single mating when mutations of mating number were frequent (Methods).

The 6 exceptions in the family models of Table 1 (third row) all occur in haploids with complete linkage, a threshold at 0.35 and high costs. (The 7 in the first row are the exceptions of weak curvature described above.) They are not a reversal but a stable association between the two genes: producers mate several times and non-producers mate once (5–12% of the population), reached from either starting point. Each type of mother sees a different part of the benefit curve (Proposition 2): a producing mother’s groups are at least half producers, where the curve is concave, while a non-producing mother’s groups are at most half producers, which here includes the convex part around the threshold. Complete linkage lets each type follow its own optimum; recombination averages them. This parallels the association between dispersal and selfishness found by Mullon et al. (2018). It does not appear in haplodiploids. In families, then, the public good favours lower relatedness for goods with diminishing returns, for gentle or low thresholds, and for steep thresholds when production is cheap or the groups of workers are small; for steep thresholds reached at high cost, single mating can be stable when mothers are haploid. When they are diploid, as in the Hymenoptera, it was not stable in any case examined. The force is the same as in groups whose founders contribute equally, but the mother’s share limits it.

### When individuals adjust their own production, relatedness is neutral

All the results above assume that an individual either produces or does not, according to its genotype. Suppose instead that a genotype specifies a probability of producing. A rare mutant that produces with an intermediate probability invaded the stable mixture of producers and non-producers in all 170 cases examined, because the groups it founds are more alike: the advantage that favours more founders. A population in which everyone produces with the same probability is stable where the benefit is concave (Proposition 5), and its groups then have the same expected composition whatever the number of founders, so that selection on the number of founders is neutral. Making groups more alike is thus the general advantage, and lower relatedness is the way to obtain it when production is fixed by genotype. That is the case when non-producers are mutants that have lost the ability to produce, as in microbes and tumours, and when the lineages within a group differ genetically in their tendency to perform a task, as the patrilines of social insect colonies do. It is not the case where every individual regulates its own production.

### Asexual populations: lower relatedness only when the good is harmful in excess

Without recombination, each founding strategy is a separate lineage with its own producer frequency, and lineages compete through the mean fitness of their groups at their own stable state. In clonal groups, higher relatedness cannot reduce cooperation when the benefit never decreases with the number of producers (Archetti 2026a). Consistently, if the benefit is non-decreasing, clonal founding gives mean fitness at least as high as any other population structure (Proposition 3): it did so for every threshold and saturating benefit examined (115 of 115), so selection maintains clonality (Fig. 6A, B, D). When the benefit is harmful in excess, clonal groups of producers overproduce, and mixed founding brings groups closer to the best composition: some number of founders above one beat clonal founding in 30 of 30 cases, and two founders already did in 26 (Fig. 6C, E). In asexual organisms such as clonal microbes or tumours, lower relatedness is therefore favoured only by goods that are harmful in excess. Without recombination, then, the shape of the benefit decides between clonal and mixed founding: goods whose benefit never decreases maintain the highest relatedness, and only goods that are harmful in excess favour lower relatedness.

**Fig. 6.**
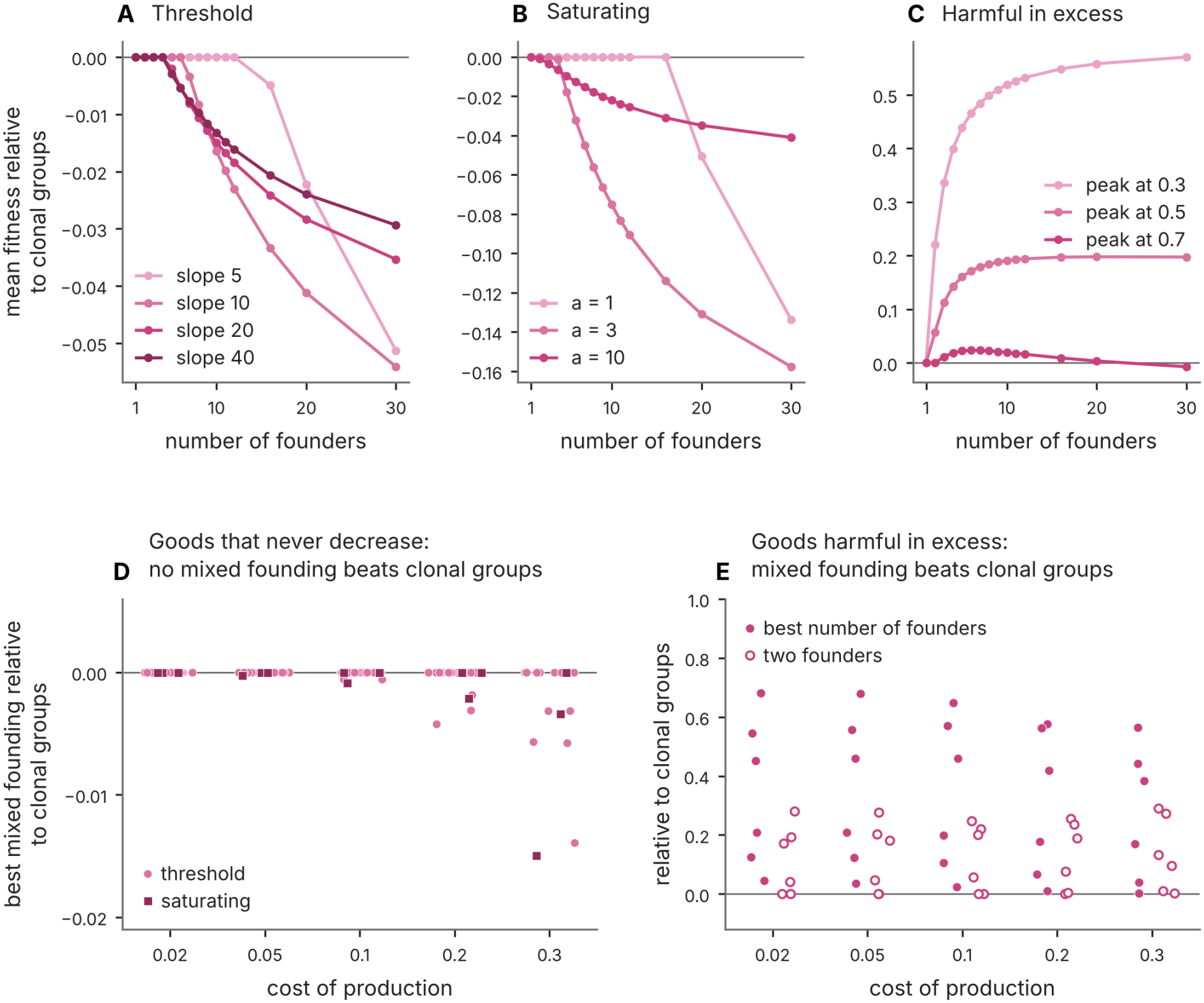
Asexual populations. Mean fitness at the stable mixture, relative to clonal groups, of lineages that found groups with f founders (groups of 10; cost 0.1 in A–C). (A) Threshold benefits (logistic, threshold 0.5, four slopes). (B) Saturating benefits, φ(u) = (1 − e^−au^)/(1 − e^−a^). (C) Benefits harmful in excess (Ricker function, φ(u) = (u/u*)^k^ e^k(1−u/u*)^, with its peak at u* and shape k; Materials and Methods). Clonal founding does best for threshold and saturating benefits; mixed founding does best when the good is harmful in excess. (D) Every threshold and saturating benefit examined, at five costs: mean fitness with the best number of founders above one, relative to clonal groups. It is never higher (115 cases; equal in 100). (E) Every benefit harmful in excess, at the same costs: the best number of founders above one (filled) and two founders (open), relative to clonal groups (30 cases). Points are spread sideways within each cost.

## Discussion

Cooperation is usually expected to select for the relatedness that supports it. For nonlinear public goods the opposite holds: wherever producers and non-producers coexist stably, an additional founder is almost always favoured, because a stable mixture requires the expected benefit to be concave, and where it is concave groups that are more alike do better, so relatedness falls. This is the strong form defined in the Introduction: relatedness falls from the highest level at which producers and non-producers coexist, instead of rising towards it. In groups whose founders contribute equally, the exceptions vanish as the number of founders grows, and the result requires no kin competition, no benefit of genetic diversity and no conflict over reproduction. The good itself is enough, provided that its benefit is nonlinear enough for producers and non-producers to coexist stably, as with thresholds, saturating benefits and goods harmful in excess, that production is fixed by genotype and that reproduction is sexual. In families the same force acts but the mother’s share limits it: more mates are favoured for goods with diminishing returns and for thresholds that are cheap to reach, and single mating can otherwise be stable. Fig. 7 summarises the results.

**Fig. 7.**
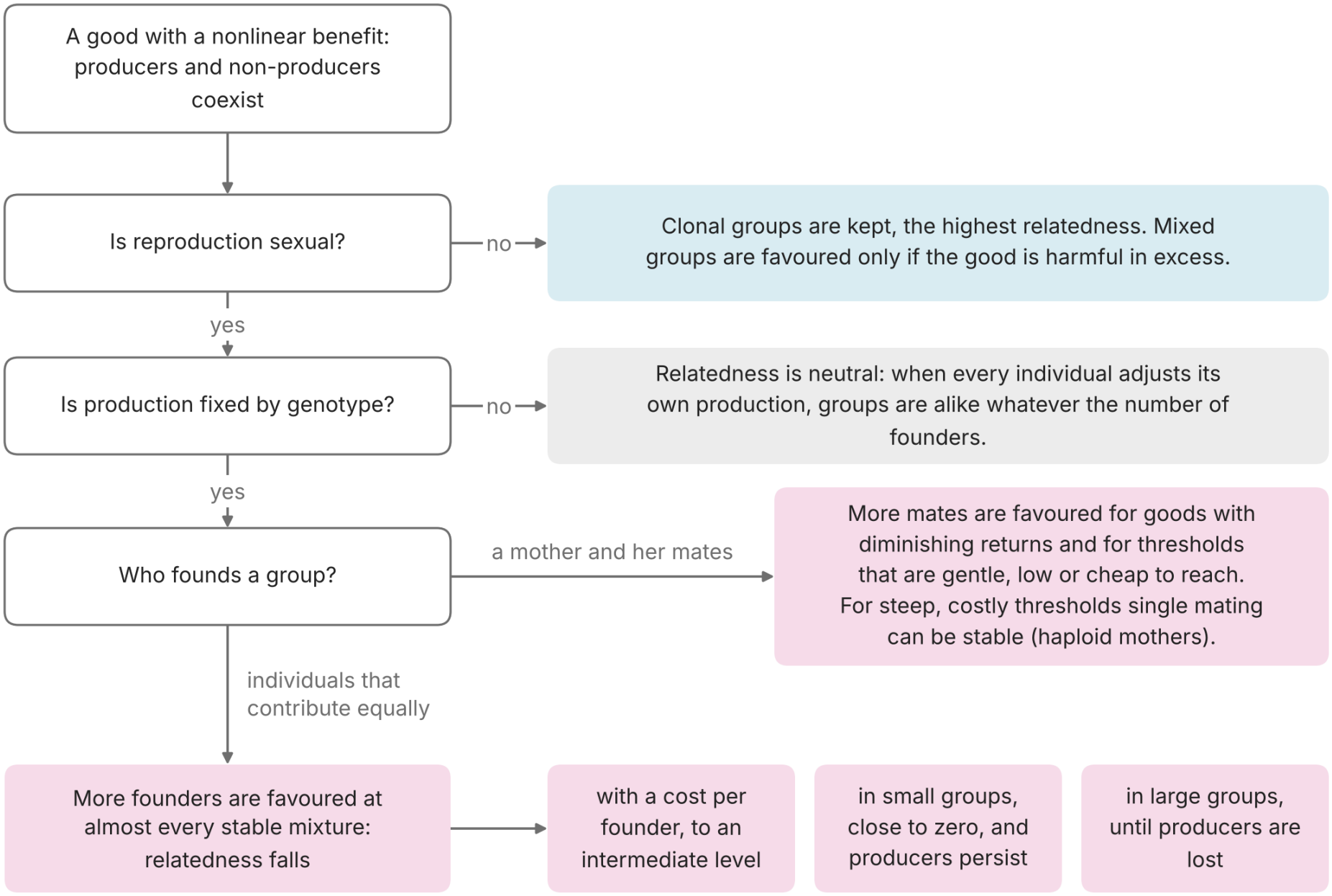
What a nonlinear public good does to relatedness: a summary. Each question (white boxes) separates cases treated in the Results; the coloured boxes give the outcome. Pink: lower relatedness is favoured; blue: the highest relatedness is maintained; grey: relatedness is neutral.

That making groups more alike pays when group fitness is concave in group composition is a consequence of Jensen’s inequality, and it has been used to explain polyandry through diploid males (Page 1980; Crozier & Page 1985) and through colony tasks with a performance threshold (Rueppell et al. 2008). In those models, however, the composition of the average colony is assumed, so either direction is possible: multiple mating is favoured if the average colony exceeds the threshold, single mating if it does not. What is new here is that this composition is set by the evolution of cooperation itself, and that a stable mixture of producers and non-producers can exist only where the expected benefit is locally concave. The same curvature that makes cooperation stable makes lower relatedness advantageous. The two conditions are related through a classical identity for Bernstein polynomials (Aramă 1957), which makes the argument exact and shows where it fails: when the curvature at the stable mixture is weak, or when a steep threshold falls between the producer fractions attainable with different numbers of founders. The identity is also why the proof is short: it gives the exact effect of one more founder, so that only the comparison with the condition for stability remains to be shown. Matessi & Karlin (1986) predicted that altruism with strongly concave benefits should be associated with intermediate relatedness, by comparing the conditions for its fixation in groups with different proportions of unrelated members, without modelling selection on that proportion. Two earlier models found that relatedness can fall: Brocchieri (1992), when the efficiency of altruism declined with the number of altruists, and Nonacs (2011), while helping was rare. Both were simulations of particular cases, and neither identified the condition that decides the direction; the present results give that condition, and show that the stable state of cooperation almost always satisfies it.

Because the result runs against a widespread expectation, it is worth stating what it does not depend on. It is not the variance-reduction argument in another guise: that argument leaves the direction open, and here the evolution of cooperation fixes it. It does not require the trait that lowers relatedness to be free: with a cost per founder, relatedness still falls, to an intermediate level. It is not an artefact of treating the two traits separately: stochastic simulations in which both mutate and recombine gave the same outcomes (Fig. 4), and exact two-locus models of families agreed with the condition derived for them (Table 1). Nor does it contradict kin selection. For a given number of founders, relatedness affects selection on cooperation as kin selection theory describes; what the results add is that the number of founders itself evolves, through the expected benefit of the groups it creates, and that in groups whose founders contribute equally this favours lower relatedness wherever cooperation is stable. The result does depend on two things. Production must be fixed by genotype: if individuals adjust their own production, groups are alike whatever their relatedness. And founders must contribute equally.

The results apply in full where four conditions hold together. First, the benefit of the good is nonlinear and producers and non-producers coexist stably. Second, production is fixed by genotype and not regulated by each individual. Third, reproduction is sexual, or there is some other form of recombination, so that the trait that sets how groups form is not inherited together with production. Fourth, founders contribute equally to the group, or the group is a family and the good is of the kind for which more mates are favoured. Table 2 lists how some systems meet these conditions. The best candidates are social insect colonies whose patrilines differ genetically in the tasks they perform, and sexual microbes that form groups by aggregation. Some of the observations that motivate the question fit less well: tumours are asexual, so that only goods harmful in excess favour polyclonal groups, and in birds and mammals helping is regulated by each individual.

**Table 2.** Where the results apply. The four conditions are a nonlinear benefit with a stable mixture of producers and non-producers; production fixed by genotype; sexual reproduction or recombination; and founders that contribute equally, or a family with a suitable good.

| **System** | **Fit** | **Why** |
|---|---|---|
| Social Hymenoptera with genetic variation among patrilines in the tendency to perform a task | Good | Families of a diploid queen were the most robust case; more mates are favoured for goods with diminishing returns and for thresholds that are gentle, low or cheap to reach. |
| Facultatively sexual microbes that aggregate, such as social amoebae and flocculating yeasts | Good in principle | Non-producers are mutants that have lost production, and founders contribute equally; the fit depends on how often recombination occurs. |
| Groups founded jointly by unrelated individuals of sexual species | Partial | Founders contribute equally, but the group usually consists of their offspring, a mixture of families that is not modelled here. |
| Bacteria with public good genes on mobile elements | Speculative | Gene transfer could play the role of recombination; not modelled here. |
| Tumours and clonal microbes | Narrow | Reproduction is asexual, so only goods that are harmful in excess favour groups of several lineages. |
| Cooperatively breeding birds and mammals | Weak | Families fit the model, but helping is mostly regulated by each individual, not fixed by genotype. |
| Humans | None | Behaviour is regulated by each individual. |

Lower relatedness does not mean less cooperation. Because the benefit is nonlinear, producers and non-producers can coexist without any relatedness, in groups formed at random, as long as a producer still affects the benefit of its own group (Archetti & Scheuring 2011, 2012). In small groups, therefore, selection removes relatedness without removing cooperation: with groups of 20, relatedness falls almost to zero and producers remain at a frequency of 0.73 (Fig. 3A). A cost per extra founder stops the fall earlier, at an intermediate level. It does mean lower mean fitness. For goods that are never harmful in excess, mean fitness is never higher than in clonal groups of producers, it fell with every additional founder for the threshold and saturating benefits examined, and it is lowest once producers are lost (Proposition 6). Cooperation collapses only where it depends on relatedness. In large groups a single producer hardly changes the benefit of its own group, so producers persist only through relatedness, and selection removes the relatedness until the stable mixture disappears and producers are lost. This is an evolutionary suicide of cooperation in a precise sense: the stability of cooperation is what makes lower relatedness advantageous, and in large groups lower relatedness is what ends cooperation. It is analogous to the evolutionary suicide of populations studied in other contexts (Parvinen 2013), but it is driven by the shape of the good rather than by demography, and what is lost is cooperation, not the population. Nor is the loss necessarily final: once producers are gone the number of founders is neutral, and if it drifts low enough producers can return and the sequence repeat, as in one of the simulations (Fig. 4). It also implies that cooperation maintained by nonlinear goods in large groups may often sit close to its tipping point (see also Archetti & Scheuring 2011).

Reproduction matters. In sexual populations selection on group formation depends on the curvature of the benefit averaged over the population. In asexual populations each founding strategy carries its own producer frequency, and clonal founding gives the highest mean fitness whenever the benefit never decreases with the number of producers, for any population structure (Proposition 3). Lower relatedness is then favoured only by goods that are harmful in excess. For tumours and clonal microbes, this predicts that groups founded by several lineages should be associated with goods harmful in excess, such as growth factors that become toxic or inhibitory at high concentration, rather than with threshold goods.

For social insects, the results offer an explanation for the order of events in which single mating was ancestral and multiple mating evolved later (Hughes et al. 2008; Boomsma 2009). That eusociality arose only under single mating is often taken to show that cooperation depends on high relatedness and maintains it. The present results separate the two: high relatedness may help cooperation arise, but once cooperation is stable it can select against relatedness. The curvature argument predicts this order. While helping first spreads, the returns to additional helpers can be convex: in Polistes wasps, colony output rises convexly with the proportion of females that stay to help, and helping then spreads more readily under single mating (Di Pietro et al. 2025); models of the origin of eusociality with a fixed mating number likewise find that departures from monogamy hinder it (Quiñones & Pen 2017). Convex returns would also favour single mating if mating number could evolve. Once producers and non-producers coexist stably, multiple mating is favoured if the colony good has diminishing returns, or a threshold that is gentle, low or cheap to reach. With haploid mothers, single mating can remain stable for a steep threshold reached at high cost (Fig. 5B), while populations that already mate several times move to more (Fig. 4C). Diploid queens make families less sharply divided, and in haplodiploids a second mate was favoured at every stable mixture examined (Fig. 5E); exceptions appeared only in large colonies with steep thresholds, for queens already mated more than once. In the Hymenoptera, then, the public good does not by itself keep queens singly mated once producers and non-producers coexist. Where single mating persists, the model points to a cost of mating, to returns that are still convex, or to worker behaviour that does not vary genetically. These predictions apply where a colony good is produced by some workers and not others and that division has a genetic basis, as in genetically variable task thresholds. Genetic-diversity explanations of polyandry that rely on threshold-like colony performance may then be special cases of the same curvature argument, with the composition of the colony set by selection rather than assumed. Where worker behaviour is fixed, so that all workers produce, selection on mating number through the public good is neutral.

The analysis has limits. Groups form at random, so kin recognition and partner choice are excluded. Reproductives compete across the whole population, so kin competition, which favours dispersal in other models (Hamilton & May 1977), is excluded by construction: the fall in relatedness shown here does not rely on it. The theorems are proved for groups whose founders contribute equally, of any size, and they assume that the output of a group per founder does not depend on the number of founders; their margin is conservative, and how often the result holds outside it was found numerically. For families the conditions are exact for any number of mates, but whether more mates are favoured depends on the benefit and the cost, and for diploid mothers they are evaluated at genotype frequencies found by iteration. Production is assumed to be fixed by genotype. The asexual results assume that lineages form groups only among themselves. Group size is fixed, and the cost of extra founders or mates is a simple constant.

The results make testable predictions. Across social insects, multiple mating should be more common where colony goods have diminishing returns or low thresholds, where they are cheap to produce, and where the groups of workers that produce them are small; within species, the benefit of additional patrilines should depend on where colonies lie on the benefit curve. In asexual systems, polyclonal groups should be associated with goods harmful in excess. Lower relatedness should be associated with goods whose production is fixed by genotype rather than regulated by each individual. And in any system where group formation can evolve, cooperation in large groups should be found close to its tipping point.

More broadly, the results reverse the usual causal arrow between relatedness and cooperation. Relatedness is usually treated as a cause of cooperation, which cooperation, once established, should then protect. For nonlinear public goods, which are the rule rather than the exception, high relatedness is neither necessary for cooperation to persist (Archetti & Scheuring 2011, 2012) nor necessarily stable once cooperation is established: cooperation itself can select against it, sometimes to the point of its own collapse. The relatedness observed in a society can then be a consequence of the goods it shares rather than the reason they are shared, and relatedness alone cannot be taken as evidence of how cooperation evolved.

## Materials and Methods

### Assumptions and notation

(A1) Groups are founded by *f* individuals drawn at random, and members descend from the founders in equal expected shares; in large groups the benefit is a function φ(*u*) of the fraction *u* of producers. (A2) The output of a group per founder does not depend on *f* except through φ. (A3) A rare mutant changes *f*; it is unlinked to the producer locus and selection is weak, so its invasion is decided at first order. Producers pay *c*; each extra founder or mate costs κ. b_k,m_(*x*) is the binomial probability of *k* in *m* trials, and [*a*, *b*, *d*; φ] is the second divided difference of φ at three points, equal to φ’’(ξ)/2 for some ξ between *a* and *d*.

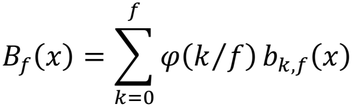

### Producers and founder number

#### Lemma 1

The expected benefit in a group is B_f_(*x*). The gradient of selection on producers is Δ_f_(*x*) = B_f_’(*x*)/*f* − *c*, so an interior rest point *x*\* is stable if and only if B_f_’’(*x*\*) < 0, where

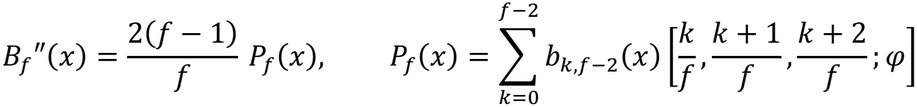

#### Lemma 2

A rare mutant founding with *g* founders has selection coefficient B_g_(*x*\*) − B_f_(*x*\*) − κ(*g* − *f*). The producer cost cancels, because the expected producer fraction in a group is *x* whatever *g* is.

#### Proposition 1

For every *x* in [0, 1],

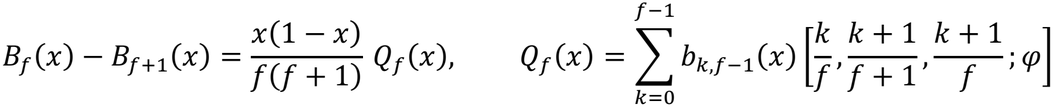

The identity is due to Aramă (1957); the inequality B_f_ ≥ B_f+1_ for convex functions is due to Temple (1954). The Bernstein framework for nonlinear public goods games is developed in Archetti (2026b). *Proof.* Raising the degree of B_f_ gives B_f_(*x*) = Σ_k_ b_k,f+1_(*x*) [λ_k_ φ((*k*−1)/*f*) + (1−λ_k_) φ(*k*/*f*)] with λ_k_ = *k*/(*f*+1). Since *k*/(*f*+1) = λ_k_ (*k*−1)/*f* + (1−λ_k_) *k*/*f*, each term of B_f_ − B_f+1_ is a convexity gap, equal to λ_k_(1−λ_k_)/*f*² times the divided difference at ((*k*−1)/*f*, *k*/(*f*+1), *k*/*f*). Finally b_k,f+1_(*x*) · *k*(*f*+1−*k*) = *f*(*f*+1) *x*(1−*x*) b_k−1,f−1_(*x*); re-indexing gives the result. ∎

### Corollary 1

If φ is concave, Q_f_ ≤ 0, so one more founder is favoured and one fewer disfavoured at every producer frequency. If φ is convex, the reverse holds, but then no interior mixture is stable.

### Theorem 1

Let φ have a Lipschitz second derivative, with L = sup|φ’’’|. If *x*\* is a stable mixture with P_f_(*x*\*) < −L/*f*, then B_f+1_(*x*\*) > B_f_(*x*\*) and B_f−1_(*x*\*) < B_f_(*x*\*). With a cost per founder, one more founder still invades if

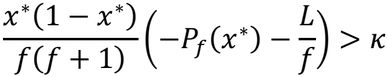

#### Proof

Every divided difference in Q_f_ and P_f_ equals φ’’/2 at a point of its interval. Couple the binomial variables as K = K’ + B, with K’ ∼ Bin(*f*−2, *x*) and B ∼ Bernoulli(*x*). The point used by Q_f_ lies in [(K’+B)/*f*, (K’+B+1)/*f*] and the point used by P_f_ lies in [K’/*f*, (K’+2)/*f*], so they are at most 2/*f* apart and |Q_f_ − P_f_| ≤ L/*f*. Hence P_f_(*x*\*) < −L/*f* implies Q_f_(*x*\*) < 0, and Proposition 1 gives B_f+1_ > B_f_. For one fewer founder, apply Proposition 1 at *f*−1: Q_f−1_ uses the same Bin(*f*−2, *x*) weights, and its intervals [*k*/(*f*−1), (*k*+1)/(*f*−1)] lie inside [*k*/*f*, (*k*+2)/*f*], so again |Q_f−1_ − P_f_| ≤ L/*f*. ∎

The bound is conservative: for logistic benefits with slopes 4–60 and *f* = 3–30, max|Q_f_ − P_f_| is 0.17 L/*f*, and every exception found numerically lies within the margin. For a logistic with slope σ, L grows as σ³ and the curvature as σ², so exceptions need *f* of order σ or less, the same scale as the condition under which fewer founders can reduce cooperation (Archetti 2026a). As *f* grows, P_f_ and Q_f_ converge uniformly to φ’’/2.

### Mothers with several mates

#### Proposition 2

Suppose the fraction of producers among a mother’s offspring is π = A + λK/*f*, where A is the mother’s own contribution (random, independent of her mates), λ > 0 is the share contributed by the fathers, and K ∼ Bin(*f*, *x*) counts producing mates. Write φ_A_(*u*) = φ(A + λ*u*). Then the expected benefit is G_f_(*x*) = E_A_ B_f_φ_A_, the producer cost cancels because E[π] does not depend on *f*, and

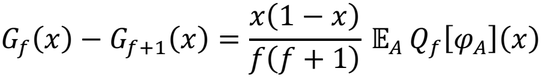

##### Proof

Apply Proposition 1 to each φ_A_ and average over A; the weights of A may depend on *x* because the identity holds at every *x*. ∎

The divided differences of φ_A_ are λ² times those of φ on [A, A + λ], so each type of mother sees only part of the benefit curve. In haploids λ = ½ and A is 0 or ½, with weights 1 − *x* and *x*; in haplodiploids A = 0, ¼ or ½, with weights equal to the frequencies of the three genotypes of queens, which are close to (1 − x)², 2x(1 − x) and x² when selection is weak. If φ is concave, more mates are favoured at every *x* in both genetic systems. With complete linkage, mating number is selected separately in each type of mother, which explains the linked polymorphism in haploids. An analogue of Theorem 1 does not hold for this model, because the producer gradient is not the derivative of G_f_; Proposition 4 gives the exact conditions and shows what stability depends on instead.

#### Proposition 4

Consider haploid mothers with f mates and large families, with the cost of production borne by the family (sterile workers). Let a = 1 if the mother is a producer and a = 0 otherwise, let K ∼ Bin(f, x) and K′ ∼ Bin(f − 1, x) count producing mates, and write δφ(u) = φ(u + 1/(2f)) − φ(u). Define

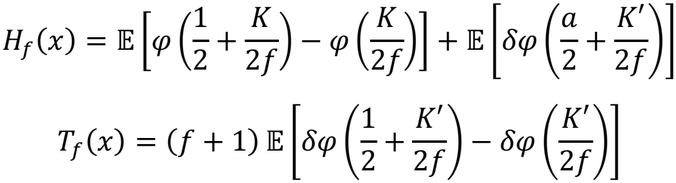

i. The frequency of producers changes in the direction of H_f_(x) − c(f + 1)/(2f), so x* is a stable mixture if and only if H_f_(x*) = c(f + 1)/(2f) and H_f_′(x*) < 0. (ii) With φ_A_ and E_A_ as in Proposition 2,

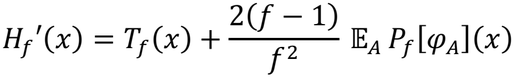

(iii) To first order, a mutant with one more mate invades if and only if E_A_Q_f_[φ_A_](x*) < 0, and |E_A_Q_f_[φ_A_] − E_A_P_f_[φ_A_]| ≤ L/(8f).

##### Proof

Families contribute reproductives in proportion to 1 + φ(π) − cπ, and the frequency of producers among the reproductives of a family is π = a/2 + K/(2f), so the frequency of producers changes in the direction of Cov(π, φ(π)) − c Var(π), with Var(π) = x(1 − x)(1 + 1/f)/4. For a variable a that is 1 with probability x and 0 otherwise, Cov(a, g(a)) = x(1 − x)[g(1) − g(0)]; for a binomial variable, Cov(K, g(K)) = f x(1 − x) E[g(K′ + 1) − g(K′)]. Applying the first to the mother and the second to her mates gives Cov(π, φ(π)) = x(1 − x)H_f_(x)/2, which is (i). For (ii), differentiate H_f_ using d/dx Σ_k_ b_k,m_(x)g(k) = m Σ_k_ b_k,m−1_(x)[g(k + 1) − g(k)]. The terms in which the difference is taken across the type of the mother add up to T_f_. The remaining term is (f − 1) E[φ(a/2 + (K″ + 2)/(2f)) − 2φ(a/2 + (K″ + 1)/(2f)) + φ(a/2 + K″/(2f))], with K″ ∼ Bin(f − 2, x), which is (2(f − 1)/f²) E_A_P_f_[φ_A_] by the definition of P_f_. For (iii), the mutant does not change the expected value of π, so it invades if and only if it raises the expected benefit, and Proposition 2 gives the condition; the bound is that of Theorem 1 applied to each φ_A_, whose third derivative is at most L/8. ∎

Part (ii) separates two sources of stability. T_f_ is the change that a producing mother makes to the effect of a producing mate. It is a difference of the benefit taken across the two clusters of families, and equals (f + 1)/(4f) times an average of φ″ over the range between them. The second term is the curvature within the clusters, (f − 1)/(4f²) times an average of φ″ there. It is the only term in groups whose founders contribute equally (Lemma 1), and by (iii) it is the term that decides whether one more mate is favoured. Its weight relative to T_f_ is (f − 1)/(f(f + 1)): zero for one mate, one sixth for two or three, and of order 1/f for many. Stability therefore rests mostly on T_f_, and a stable mixture at which one more mate is not favoured requires T_f_(x*) < (f − 1)L/(4f³): a producing mate must add less, or hardly more, in the families of producing mothers than in those of non-producing mothers. This is why no analogue of Theorem 1 holds in families.

#### Corollary 2 (one mate)

Let d_0_ = φ(½) − φ(0), d_1_ = φ(1) − φ(½), D_0_ = φ(0) − 2φ(¼) + φ(½) and D_1_ = φ(½) − 2φ(¾) + φ(1). With one mate, H_1_ = 2[(1 − x)d_0_ + xd_1_], T_1_ = 2(d_1_ − d_0_) and E_A_Q_1_[φ_A_] = 2[(1 − x)D_0_ + xD_1_]. Hence (i) producers and non-producers coexist stably if and only if d_1_ < c/2 < d_0_, at the frequency x* = (d_0_ − c/2)/(d_0_ − d_1_); (ii) to first order, a mutant mating twice invades if and only if (1 − x*)D_0_ + x*D_1_ < 0; (iii) condition (i) does not imply (ii): the benefit with φ(0) = φ(¼) = 0, φ(½) = φ(¾) = 0.6 and φ(1) = 1 has d_1_ < d_0_ and D_0_, D_1_ > 0.

If φ is concave, D_0_ and D_1_ are not positive and a second mate is always favoured. For a sigmoid benefit with D_0_ > 0 > D_1_, a second mate is favoured if and only if x* > D_0_/(D_0_ − D_1_), that is, if the cost is below a critical value. In finite families φ is replaced by its Bernstein polynomial β_n_; for 10 workers and a logistic benefit with threshold 0.35, the critical cost is 0.893 for slope 20 and 0.790 for slope 40, and in the exact two-locus model with free recombination a mutant mating twice invaded up to costs of 0.90 and 0.80 and failed from 0.91 and 0.81 (costs in steps of 0.01), so the first-order condition places the boundary 0.01–0.02 too low. If the cost is borne by each producer instead, c(f + 1)/(2f) is replaced by 2c in Proposition 4, and stable mixtures extend to higher costs, where exceptions are more common.

#### Corollary 3 (many mates)

As f grows, H_f_(x) tends to φ(½ + x/2) − φ(x/2), T_f_(x) to [φ′(½ + x/2) − φ′(x/2)]/2, and 8E_A_Q_f_[φ_A_](x) to (1 − x)φ″(x/2) + xφ″(½ + x/2). With many mates, therefore, a mixture x* is at rest if φ(½ + x*/2) − φ(x*/2) = c/2, it is stable if φ′(½ + x*/2) < φ′(x*/2), and more mates are favoured if (1 − x*)φ″(x*/2) + x*φ″(½ + x*/2) < 0. Suppose that φ is increasing, with φ″ > 0 below h and φ″ < 0 above it, and that h < ½. If φ(1) − φ(½) < c/2 ≤ φ(h + ½) − φ(h), there is a stable mixture with x* ≥ 2h, and more mates are favoured there.

##### Proof

K/f converges to x, which gives the limits. For the last statement, g(u) = φ(u + ½) − φ(u) is strictly decreasing on [h, ½], because φ′ is strictly decreasing above h. So g(u) = c/2 has one root u* = x*/2 in [h, ½), at which g′ < 0, φ″(u*) ≤ 0 and φ″(u* + ½) < 0. ∎

With many mates the families of non-producing mothers all have a fraction x/2 of producers and those of producing mothers ½ + x/2, and only the curvature of the benefit at these two compositions matters. For a logistic benefit with a steep threshold, φ(h + ½) − φ(h) is close to half of the maximum benefit, so the last statement covers costs up to about that maximum. For finite f, conditions (i) and (iii) of Proposition 4 are finite sums; they were evaluated without approximation for the results in the text (below).

##### Diploid mothers

When mothers are diploid, the frequencies of their genotypes at a stable mixture are not in Hardy–Weinberg proportions and have no closed form, but the condition for one more mate is exact once they are known. In haplodiploids, let queens with i = 0, 1 or 2 producer alleles have frequencies g_i_, let males carry the producer allele with frequency y, and let a worker produce with probability equal to her frequency of the allele. Then π = i/4 + K/(2f) with K ∼ Bin(f, y), and Proposition 2 gives G_f_ − G_f+1_ = [y(1 − y)/(f(f + 1))] Σ_i_ g_i_Q_f_[φ_i/4_](y). A queen mated once is therefore invaded by one mated twice, to first order, if and only if g_0_D_0_ + g_1_D_¼_ + g_2_D_½_ < 0, where D_A_ = φ(A) − 2φ(A + ¼) + φ(A + ½): the three terms are the curvatures of the benefit in the families of the three kinds of queen. I obtained g_i_ and y by iterating the exact recursion for one locus (below). When fathers are diploid, or alleles are dominant, the contribution of the fathers to a family is the mean Ȳ_f_ of f independent values Y_j_ that are no longer only 0 or 1, and the identity of Proposition 1 is replaced by

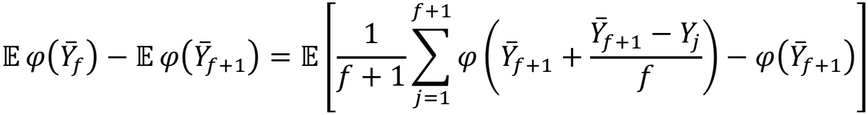

which holds for any distribution of the Y_j_, because the mean of f of them is the mean of f + 1 with one left out at random. The right-hand side is an average of convexity gaps. Given the genotype of the mother, the fraction of producers in a family is a linear function of Ȳ_f_ whatever the dominance, so Corollary 1 extends to every genetic system: if φ is concave, more mates are favoured at every frequency of producers.

### Mixed strategies

#### Proposition 5

Suppose that a genotype produces with probability q, and that groups are large and founded by f individuals. (i) In a population fixed for p, a rare mutant q has fitness W(q, p) = φ(p + (q − p)/f) − cq; a strategy p* with φ′(p*) = cf is convergence stable and cannot be invaded if and only if φ″(p*) < 0. (ii) In a population fixed for p* every group has the same fraction p* of producers whatever the number of founders, so a mutant with a different number of founders has the same fitness as a resident. (iii) In a population of producers and non-producers at a stable mixture x*, a rare mutant q has fitness W(q) = Σ_k_ b_k,f−1_(x*) φ((q + k)/f) − cq, with W(0) = W(1). Moreover,

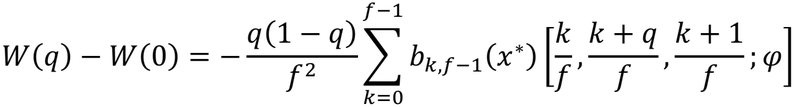

so the mutant invades if and only if this average of divided differences is negative. It is negative for every q between 0 and 1 if P_f_(x*) < −L/f.

##### Proof

The lineage of a rare mutant is a fraction 1/f of its group, which gives W in (i) and (iii). In (i), ∂W/∂q = φ′/f − c vanishes at p*; its derivative with respect to p is φ″(p*)/f and ∂²W/∂q² = φ″(p*)/f², so both conditions are φ″(p*) < 0. (ii) is immediate; in finite groups the number of producers is binomial with probability p*, again whatever f. In (iii), W(1) − W(0) is the gradient of selection on producers, which vanishes at x*. Since (q + k)/f = (1 − q)k/f + q(k + 1)/f, W(q) − (1 − q)W(0) − qW(1) is a sum of convexity gaps, each equal to −q(1 − q)/f² times a divided difference. Each divided difference is φ″/2 at a point of [k/f, (k + 1)/f], which is at most 2/f from the point used by P_f_ under the coupling of Theorem 1. ∎

In (iii), W had its maximum at an intermediate q in all 170 stable mixtures examined (logistic benefits with slopes 8, 15, 30, 60, thresholds 0.3, 0.5, 0.7 and costs 0.02, 0.05, 0.1; 2, 3, 4, 6, 8, 12 or 20 founders), so a mixed strategy invades. Every q between 0 and 1 invaded in 143 of them (999 values of *q* from 0.001 to 0.999; 146 with the 19 values from 0.05 to 0.95).

### Finite groups

#### Theorem 2

Suppose that each of the n members of a group descends from a random founder, so that the number J of producers, given K producing founders, is Bin(n, K/f), and let β_n_(p) = Σ_j_ b(j) b_j,n_(p) be the Bernstein polynomial of the benefit of degree n. (i) The expected benefit is B_f_β_n_, so Proposition 1 and Corollary 1 hold with φ replaced by β_n_. (ii) The gradient of selection on producers is

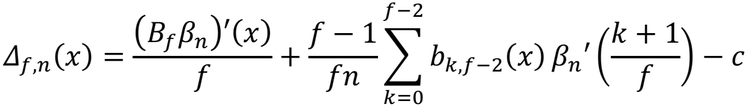

where the last sum is the effect of a producer on its own group. (iii) Its derivative is

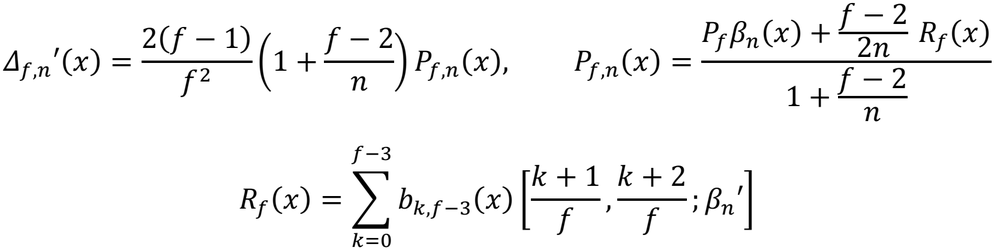

where [a, b; g] = (g(b) − g(a))/(b − a), so a mixture x* is stable if and only if P_f,n_(x*) < 0. (iv) With L_n_ = sup|β_n_‴|, |Q_f_β_n_ − P_f,n_| ≤ L_n_/f and |Q_f−1_β_n_ − P_f,n_| ≤ L_n_/f. Theorem 1 therefore holds in groups of any size, with P_f_ replaced by P_f,n_ and L by L_n_. (v) If b(j) = φ(j/n), then L_n_ ≤ (1 − 1/n)(1 − 2/n)L.

##### Proof

(i) J given K is binomial, so E[b(J) | K] = β_n_(K/f). (ii) Producers and non-producers differ in fitness by Cov(J, b(J))/(nx(1 − x)) − c. For a binomial variable, Cov(K, g(K)) = x(1 − x) dE[g(K)]/dx. Conditioning on K, Cov(J, b(J)) = Cov(nK/f, β_n_(K/f)) + E[Cov(J, b(J) | K)]. The first term is (n/f)x(1 − x)(B_f_β_n_)′(x). The second is E[(K/f)(1 − K/f)β_n_′(K/f)], by the same formula applied to J given K, and E[K(f − K)g(K)] = f(f − 1)x(1 − x) Σ_k_ b_k,f−2_(x)g(k + 1). (iii) Differentiate, using Lemma 1 for the first term and d/dx Σ_k_ b_k,m_(x)g(k) = m Σ_k_ b_k,m−1_(x)[g(k + 1) − g(k)] for the second. (iv) P_f_β_n_ is an average of β_n_″/2 as in Theorem 1, and R_f_ is an average of β_n_″ at points of [(k + 1)/f, (k + 2)/f], with k ∼ Bin(f − 3, x). Write the binomial variable of Q_f_ as that of R_f_ plus two independent Bernoulli variables: the point used by Q_f_ then lies in [k/f, (k + 3)/f] and is at most 2/f from the point used by R_f_, as it is from the point used by P_f_. P_f,n_ is a weighted mean of P_f_β_n_ and R_f_/2, which gives the first bound. For the second, the intervals of Q_f−1_ lie inside those of P_f_, as in Theorem 1, and these contain the intervals of R_f_. (v) β_n_‴(p) = n(n − 1)(n − 2) Σ_j_ b_j,n−3_(p)Δ³b(j), and the third difference Δ³b(j) equals φ‴/n³ at some point. ∎

As n grows, P_f,n_ tends to P_f_ and Theorem 1 is recovered. As f grows with n fixed, it tends to β_n_″/2, whose sign decides stability in groups formed at random. L_n_ is finite for every benefit, including a sharp threshold, for which L is not: the sampling of members smooths the benefit, which is why exceptions due to granularity are rare in groups of 10–20. The bound is conservative here too. For logistic benefits (slopes 4–60, thresholds 0.3, 0.5 and 0.7), 5–100 members and 2–30 founders, max|Q_f_β_n_ − P_f,n_| was 0.35 L_n_/f. Of 5,531 stable mixtures in groups of 10, 20, 50 and 100 (the same benefits and saturating ones with a = 2 and 5; costs 0.02–0.3; 2–30 founders), one more founder was favoured at 5,525, and the 6 exceptions lay within the margin.

### Mean fitness

#### Proposition 6

Let x_f_ be a stable mixture in large groups with f founders and V_f_ = B_f_(x_f_) − cx_f_ the mean fitness there. (i) V_f_ = Σ_k_ b_k,f−1_(x_f_)φ(k/f), the fitness of a non-producer; if φ is non-decreasing, φ(0) ≤ V_f_ ≤ φ(1) − c. (ii) The derivative of B_f_(x) − cx at x_f_ is c(f − 1), so mean fitness would rise with more producers. (iii) Let S_f_ = B_f+1_(x_f_) − B_f_(x_f_) be the advantage of a mutant with one more founder. Then

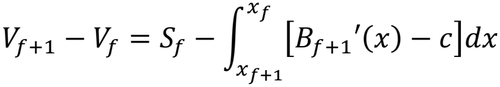

If x_f+1_ < x_f_ and B_f+1_ is concave between them, V_f+1_ − V_f_ ≤ S_f_ − (x_f_ − x_f+1_)[B_f+1_′(x_f_) − c].

##### Proof

i. At an interior rest point producers and non-producers have the same fitness. A non-producer descends from a non-producing founder, so the fraction of producers in its group is k/f with k ∼ Bin(f − 1, x_f_); a producer has fitness Σ_k_ b_k,f−1_(x_f_)φ((k + 1)/f) − c, which is at most φ(1) − c. (ii) B_f_′(x_f_) = cf by Lemma 1. (iii) Add and subtract B_f+1_(x_f_) − cx_f_. If B_f+1_ is concave on the interval, B_f+1_′ is at least B_f+1_′(x_f_) there. ∎

By (i), mean fitness with any number of founders is at most that of clonal groups of producers and at least that of a population without producers, which it reaches when cooperation collapses. By (ii), raising the frequency of producers would raise the mean benefit f times faster than the mean cost, so producers are too few for the good of the group at every stable mixture. By (iii), a step that is favoured (S_f_ > 0) still lowers mean fitness unless the fall in producers is smaller than S_f_/[B_f+1_′(x_f_) − c], which is close to S_f_/(c(f − 1)). That can happen, so the fall in mean fitness is not a theorem; how often it happens was found numerically (below).

### Where cooperation collapses

#### Large groups

For a step benefit at *h*, B_f_(*x*) is the probability that at least *k* = ⌈*fh*⌉ of *f* founders are producers, so B_f_′(*x*)/*f* = b_k−1,f−1_(*x*): the gradient of selection plus the cost is the probability that one founder’s lineage is pivotal, exactly as in a well-mixed threshold game in groups of *f* (Archetti 2026b, Section 7). Producers persist only if *c* is below the peak of this probability, which is the envelope of the Bernstein basis at (*k* − 1)/(*f* − 1) (Mabry & Ábrego 2004) and falls as *f* grows (Archetti 2026b). Selection that adds founders therefore removes the stable mixture once *f* exceeds

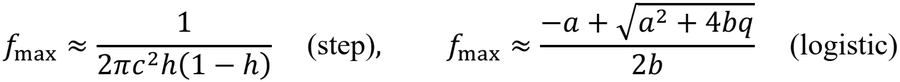

with *a* = *h*(1 − *h*), *b* = 8/(πσ²) and *q* = 1/(2π*D*²*c*²), where *D* is the normalising denominator of the logistic benefit. The logistic formula combines the two sources of spread around the threshold, the composition of the group and the width of the benefit’s rise (Archetti 2026b); the sharp-threshold formula alone, or the smooth-benefit formula σ/(4*c*) alone, fails for intermediate slopes (Table 3).

**Table 3.**
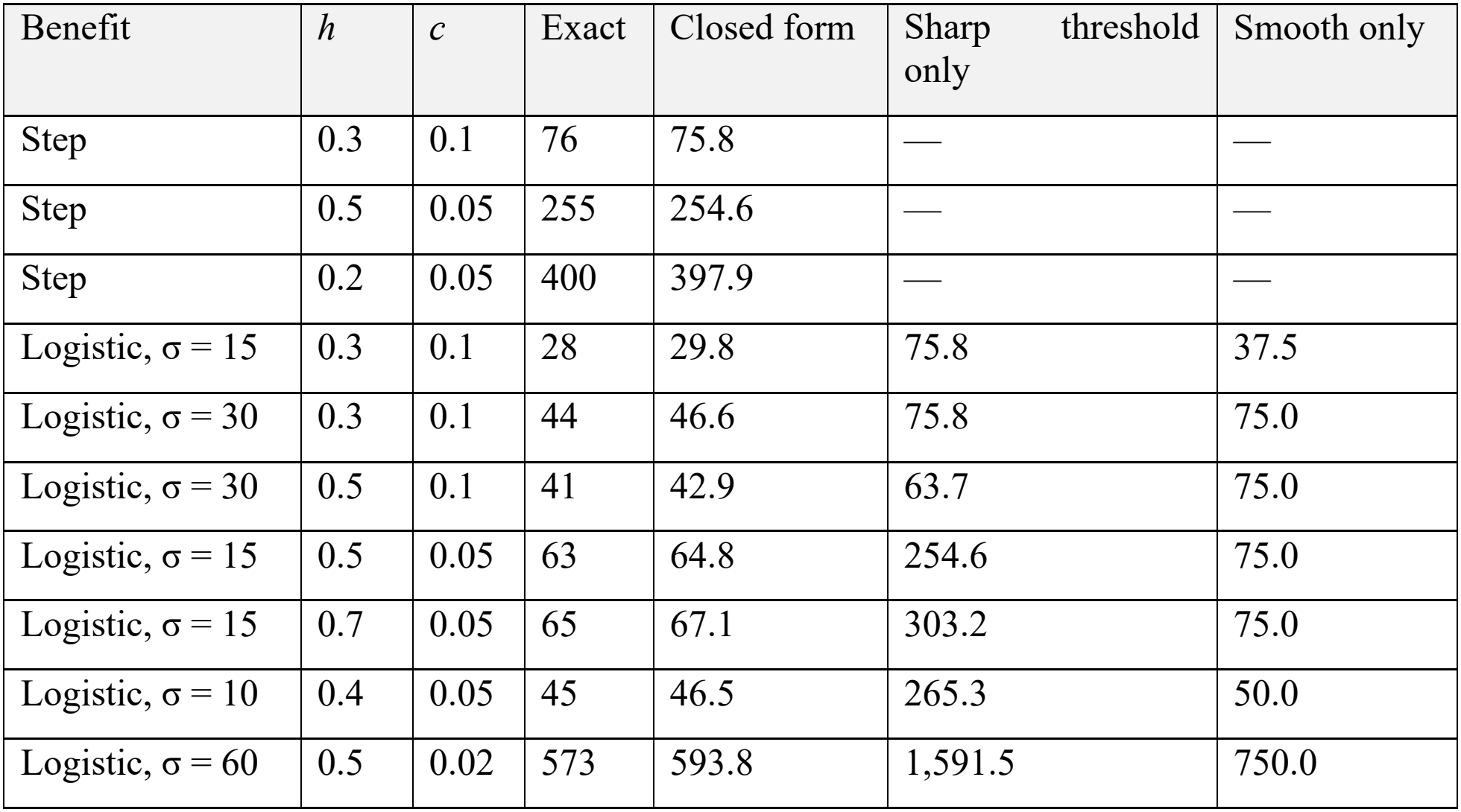
Largest number of founders with a stable mixture in large groups.

| Benefit | *h* | *c* | Exact | Closed form | Sharp threshold only | Smooth only |
|---|---|---|---|---|---|---|
| Step | 0.3 | 0.1 | 76 | 75.8 | — | — |
| Step | 0.5 | 0.05 | 255 | 254.6 | — | — |
| Step | 0.2 | 0.05 | 400 | 397.9 | — | — |
| Logistic, σ = 15 | 0.3 | 0.1 | 28 | 29.8 | 75.8 | 37.5 |
| Logistic, σ = 30 | 0.3 | 0.1 | 44 | 46.6 | 75.8 | 75.0 |
| Logistic, σ = 30 | 0.5 | 0.1 | 41 | 42.9 | 63.7 | 75.0 |
| Logistic, σ = 15 | 0.5 | 0.05 | 63 | 64.8 | 254.6 | 75.0 |
| Logistic, σ = 15 | 0.7 | 0.05 | 65 | 67.1 | 303.2 | 75.0 |
| Logistic, σ = 10 | 0.4 | 0.05 | 45 | 46.5 | 265.3 | 50.0 |
| Logistic, σ = 60 | 0.5 | 0.02 | 573 | 593.8 | 1,591.5 | 750.0 |

The closed form is within 1% for step benefits and overestimates by 1.5–21 founders (at most 6.4%) for logistic ones. Step benefits are computed as defined, with φ(*h*) = 1. When *fh* is an integer this is not the limit of steep logistic benefits, in which a group exactly at the threshold receives half of the benefit (Archetti 2026a); with that convention the only change in the table is 399 instead of 400 in the third row.

### Finite groups

In a group of *n* formed from *f* founders, the fraction of producers among a member’s *n* − 1 partners has variance *x*(1 − *x*)[1/*f* + (1 − 1/*f*)/(*n* − 1)]: the founders’ composition and the sampling of the group add. The group therefore behaves like a large group founded by *n*_eff_ = 1/[1/*f* + (1 − 1/*f*)/(*n* − 1)] individuals, the expression of Archetti (2026a) with relatedness 1/*f*. In every walk of Fig. 3 that ended in collapse, *n*_eff_ at the moment producers were lost lay between *f*_max_ − 0.4 and *f*_max_ + 1.2, where *f*_max_ is the exact large-group limit (Table 4). In the wider scan of Fig. 3F (logistic σ ∈ {10, 15, 30}, *h* ∈ {0.3, 0.4, 0.5}, *c* ∈ {0.05, 0.1}, *n* ∈ {50, 100, 200, 400}, up to 1,000 founders) producers were lost in 62 of 72 combinations, with *n*_eff_ between *f*_max_ − 0.7 and *f*_max_ + 1.7; in the other 10 the bound below was not met.

**Table 4.** Founder number at which producers were lost in finite groups, and the effective number at that point.

| Benefit (*h*, *c*) | Large-group limit | *n* | *f* at loss | *n*<sub>eff</sub> |
|---|---|---|---|---|
| σ = 30 (0.3, 0.1) | 44 | 80, 100, 150, 200 | 102, 82, 64, 58 | 44.8, 45.1, 45.0, 45.1 |
| σ = 15 (0.3, 0.1) | 28 | 40, 60, 80, 100, 150, 200 | 103, 56, 45, 41, 36, 34 | 28.5, 29.0, 28.9, 29.2, 29.2, 29.2 |
| σ = 30 (0.5, 0.1) | 41 | 50, 100, 200 | 234, 70, 52 | 40.7, 41.2, 41.4 |
| σ = 15 (0.5, 0.05) | 63 | 100, 200 | 171, 92 | 62.9, 63.1 |
| σ = 15 (0.7, 0.05) | 65 | 100, 200 | 190, 98 | 65.3, 65.9 |

Because *n*_eff_ < *n* − 1 whatever *f*, producers can be lost only in groups with *n* − 1 > *f*_max_, and, with at most *F* founders, only if *n* − 1 > (1 − 1/*F*)/(1/*f*_max_ − 1/*F*). This explains which groups kept their producers: with *F* = 300 the bound is *n* ≥ 49 for σ = 30, *h* = 0.5 (producers lost from *n* = 50) and *n* ≥ 81 and 84 for σ = 15, *h* = 0.5 and 0.7 (kept at *n* = 50, lost at 100); with *F* = 200 it is *n* ≥ 58 for σ = 30, *h* = 0.3 (kept at *n* ≤ 60, where the walk stalled at *f* = 177 with *n*_eff_ = 44.4, just at the limit; lost from 80) and *n* ≥ 34 for σ = 15, *h* = 0.3 (lost from 40).

### Asexual populations

#### Proposition 3

Suppose lineages reproduce clonally, each forms groups only among its own members, and lineages compete through the mean fitness at their own stable state. If b is non-decreasing, clonal founding gives mean fitness at least as high as any other population structure at any of its rest points.

##### Proof

With clonal groups, producers fix if b(*n*) − *c* > b(0) and are lost otherwise, so mean fitness is max(b(*n*) − *c*, b(0)). At an interior rest point of any other structure, producers and non-producers have equal expected fitness, so mean fitness equals the producers’ fitness, E[b(J) | producer] − *c* ≤ b(*n*) − *c*. At the boundaries mean fitness is b(*n*) − *c* or b(0). ∎

Because mean fitness at an interior rest point also equals the non-producers’ fitness, another structure can beat clonal founding only if

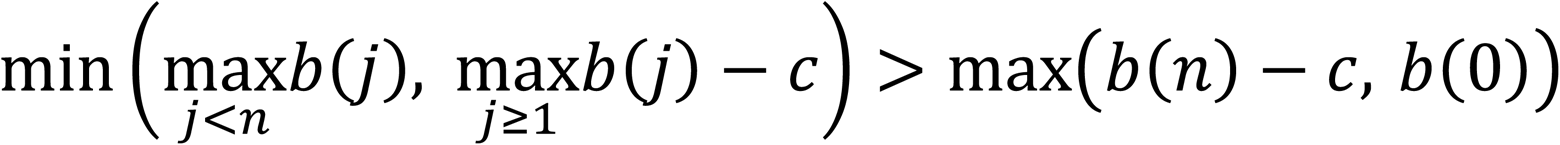

which requires a benefit that is not monotone.

### Numerical analysis

#### Benefit functions

Logistic: φ(*u*) = [ℓ(σ(*u* − *h*)) − ℓ(−σ*h*)] / [ℓ(σ(1 − *h*)) − ℓ(−σ*h*)], with ℓ(*z*) = 1/(1 + e⁻ᶻ), slope σ and threshold *h*. Saturating: φ(*u*) = (1 − e⁻ᵃᵘ)/(1 − e⁻ᵃ). Harmful in excess (Ricker): φ(*u*) = (*u*/*u*\*)ᵏ exp[*k*(1 − *u*/*u*\*)], with peak 1 at *u*\*. In finite groups b(*j*) = φ(*j*/*n*).

#### Rest points

The producer gradient was evaluated on a grid of 250–800 producer frequencies and sign changes were refined with Brent’s method. A rest point is stable if the gradient changes from positive to negative; *x* = 0 and *x* = 1 are stable if the gradient is negative at 0 or positive at 1.

##### First-order invasion (**Table 1**, first row)

Groups of 10 and 20; logistic σ ∈ {4, 8, 15, 30, 60} and *h* ∈ {0.15, 0.3, 0.45, 0.6, 0.75, 0.9}; saturating *a* ∈ {0.5, 2, 5, 20}; Ricker *u*\* ∈ {0.2, 0.4, 0.6, 0.8} and *k* ∈ {0.5, 1, 2, 4}; *c* ∈ {0.01, 0.03, 0.1, 0.2, 0.4}; *f* = 2–10. At each stable interior mixture, I recorded the signs of E[b(J)] with *f* + 1 and *f* − 1 founders minus E[b(J)] with *f* founders. One more founder was favoured at 2,547 of the 2,553 stable mixtures and one fewer was disfavoured at 2,548; both held at 2,546, the number in Table 1.

**Exceptions (****Fig. 2**G–I)

Large groups, logistic benefits, *f* = 2–30. For each slope, threshold and *f*, the stable branch was traced on 8,001 producer frequencies as the cost *c*(*x*) = B_f_’(*x*)/*f* at which *x* is a rest point, restricted to B_f_’’(*x*) < 0. The share of the cost range with an exception is the integral of |d*c*/d*x*| over points with Q_f_(*x*) ≥ 0 divided by the same integral over the whole stable branch, averaged over thresholds that have a stable branch. Fig. 2E, F: logistic σ = 10, *h* = 0.4, *f*= 2–30, *c* ∈ {0.03, 0.06, 0.12}; rest points of the gradient on 4,001 producer frequencies, with the signs of *B*_f_″ and of *B*_f+1_ − *B*_f_ at each.

### Two-locus models (Table 1, other rows)

Haplotypes combine a mating-number allele (M or m) and a producer allele. A mother of type M mates with *f*′ males and one of type m with *f* males; in haplodiploid queens M is dominant. In haploids, each offspring inherits the producer allele from the mother with probability ½ and otherwise from a random mate, with recombination rate ρ between the two loci. In haplodiploids, each daughter receives a maternal gamete (recombination ρ in the queen) and the haplotype of a random mate, and is a producer with probability equal to half her number of producer alleles; sons receive a maternal gamete. With the producer fraction π of a colony, the number of producers among *n* = 10 workers is Bin(*n*, π) and colony output is 1 + E[b(J)] − *c*π. Each colony contributes reproductives in proportion to its output. The recursion is exact over all colony types (mother’s genotype and composition of her mates). The resident equilibrium was found by iterating 3,000 generations from producer frequencies 0.95 and 0.5 and keeping the higher; the mutant was introduced at frequency 10⁻³ in linkage equilibrium and followed for 3,000–4,000 generations, and the outcome is the direction of change. The linked polymorphism was followed for 60,000 generations from both starting points. Haploid mixed set: logistic σ ∈ {10, 30}, *h* ∈ {0.3, 0.5, 0.7}; saturating *a* ∈ {3, 10}; Ricker *u*\* = 0.5, *k* ∈ {1, 3}; *c* ∈ {0.05, 0.1, 0.2}; ρ ∈ {0, 0.05, 0.5}. Haploid logistic set: σ ∈ {5, 10, 20, 40}, *h* ∈ {0.2, 0.35, 0.5, 0.65, 0.8}, *c* ∈ {0.1, 0.2, 0.3, 0.4, 0.5}, ρ ∈ {0, 0.5}. Haplodiploid: the same logistic benefits plus saturating *a* ∈ {3, 10} and Ricker *u*\* = 0.5, *k* ∈ {1, 3}; *c* ∈ {0.1, 0.2, 0.3, 0.4}; ρ ∈ {0, 0.5}. Resident–mutant pairs (1, 2), (2, 1), (2, 3) and (3, 2) mates.

### Families, first order (Fig. 5)

Haploid mothers with f mates, large families or 10 or 50 workers (φ replaced by β_n_). The producer gradient is Cov(π, φ(π)) − c Var(π), with Var(π) = x(1 − x)(1 + 1/f)/4, evaluated exactly over the mother’s type and the number of producing mates on 4,001 producer frequencies; stable mixtures are the points where Cov(π, φ(π))/Var(π) decreases with x, at costs between 0 and 1. One more mate is favoured where G_f+1_ > G_f_. Shares of the cost range were computed as for Fig. 2 and averaged over thresholds 0.15–0.9, for slopes 4–60 and 1 to 128 mates. For slopes 4, 8, 15, 30 and 60 the share with an exception was 0, 3, 36, 54 and 64% with one mate in large families, 0, 0, 2, 10 and 14% with one mate and 10 workers, and 0, 0, 27, 33 and 33% with four mates in large families (none with four mates and 10 workers). With more mates in large families the share fell: for slopes 15, 30 and 60 it was 18, 19 and 9% with 8 mates, 9, 10 and 8% with 16, 4, 6 and 5% with 32, 1, 3 and 3% with 64, and 0, 2 and 2% with 128. In the limit of many mates (Corollary 3) it was 0 for every slope and every threshold with a stable mixture. Saturating benefits (a ∈ {0.5, 2, 5, 20}) gave no exception. Ricker benefits (u* ∈ {0.2, 0.4, 0.6, 0.8}, k ∈ {0.5, 1, 2, 4}) gave none for k ≤ 1; almost all of their exceptions were for k = 4, whose rise is threshold-like.

#### Haplodiploid families, one locus (*Fig. 5E*)

Queens have 0, 1 or 2 producer alleles and mate with f males drawn at random. Each daughter receives one maternal allele and the allele of a random mate, and produces with probability equal to half her number of producer alleles; sons receive one maternal allele. Colonies contribute reproductives of both sexes in proportion to 1 + φ(π) − cπ, with β_n_ in place of φ for 10 or 50 workers. The recursion for the frequencies of the three genotypes of queens and of the allele in males was iterated from allele frequencies 0.9 and 0.4 until it changed by less than 10^−12^ (at most 6,000 generations), keeping the polymorphic equilibrium with the higher frequency, and the condition for one more mate (above) was evaluated there. Logistic σ ∈ {4, 8, 15, 30, 60}, h ∈ {0.15, 0.3, 0.45, 0.6, 0.75, 0.9}; 25 costs from 0.02 to 0.98; 1, 2, 4, 8, 16 and 32 mates, and the limit of many mates. Queens mated once: a second mate was favoured at 291 of 291 stable mixtures in large families, 252 of 252 with 10 workers and 280 of 280 with 50. With 10 or 50 workers and 1–32 mates, one more mate was favoured at all 4,146 stable mixtures; with many mates, at 329 of 329 and 383 of 385. In large families with 2–32 mates it was favoured at all 1,000 stable mixtures with σ ≤ 15, at 467 of 495 with σ = 30 and at 390 of 500 with σ = 60; with many mates, at 198 of 198, 75 of 99 and 75 of 100. Saturating benefits (a ∈ {0.5, 5, 20}) and Ricker benefits ((u*, k) = (0.4, 1), (0.6, 2) and (0.4, 4)) gave no exception with 1 or 4 mates or with many. The condition predicted the outcome of the exact two-locus model in all 96 cases with 200 workers above, including its 4 failures. Fig. 5E uses 111 thresholds, 79 costs and 8,000 generations.

### Two-locus models at higher costs and in larger families

Same models, free recombination, residents with 1 or 2 mates and mutants with one more; logistic σ ∈ {10, 20, 40}, h ∈ {0.2, 0.35, 0.5}, c ∈ {0.1, 0.3, 0.5, 0.7, 0.9}; 10 or 50 workers. Haploids: 49 of 50 (10 workers) and 48 of 58 (50 workers) mutants invaded; the failures were at h = 0.35 with one mate (costs 0.3–0.9) and at h = 0.2 with two mates and σ = 40 (costs 0.7 and 0.9). Haplodiploids: 70 of 70 and 78 of 78. Haplodiploids with 200 workers, σ ∈ {20, 40, 80}, h ∈ {0.15, 0.25, 0.35, 0.45}, c ∈ {0.3, 0.5, 0.7, 0.9}: 92 of 96; the failures were at h = 0.45 with two mates.

### Diploid families

Mother and mates diploid; an offspring with 0, 1 or 2 producer alleles produces with probability 0, d or 1, with d = ½ (additive), 1 (dominant) or 0 (recessive); the cost is borne by the family. Genotype frequencies were iterated to equilibrium from allele frequencies 0.9 and 0.4, and one more mate is favoured, to first order, if it raises the expected benefit of a family. Logistic σ ∈ {5, 20, 40}, h ∈ {0.2, 0.35, 0.5}; saturating a = 3; Ricker u* = 0.5, k = 1; c ∈ {0.1, 0.3, 0.5, 0.7, 0.9}; 1, 2 or 4 mates. One more mate was favoured in 392 of 392 cases with 10 workers and in 399 of 419 in large families; the 20 failures had σ = 20 or 40. *Exact two-locus model.* Mothers and fathers are diploid at both loci; a mother that carries the mating-number allele M mates with f + 1 males and any other with f; each offspring receives one maternal and one paternal gamete, with recombination ρ in both parents; colonies contribute reproductives in proportion to 1 + φ(π) − cπ. The recursion is exact: the sum over the genotypes of the mates is carried by the number of producer alleles among them. Same benefits, dominance, costs and numbers of mates as above; the mutant was introduced at 10^−3^ at the resident equilibrium and its frequency compared between generations 2,000 and 4,000. With 10 workers the mutant increased in 390 of 390 cases with ρ = 0.5 and, for additive production, in 134 of 134 with ρ = 0.05 and 132 of 134 with ρ = 0 (the two failures at σ = 20 and 40, h = 0.35, c = 0.9 and one mate). In large families with ρ = 0.5 it increased in 399 of 419. The first-order condition predicted all 943 outcomes with recombination.

#### Replacement

Exact two-locus models with 10 workers and free recombination; residents with 1 or 2 mates and mutants with one more, introduced at 10^−3^ and followed until they exceeded 0.99 (haploids) or 0.9 (haplodiploids and diploids, in which the mutant allele is dominant and the last copies of the resident allele are removed slowly), or for 300,000 generations. Logistic σ ∈ {10, 20, 40} (haploids and haplodiploids) or {5, 20, 40} (diploids, additive and dominant production), h ∈ {0.2, 0.35, 0.5}, c ∈ {0.1, 0.3, 0.5}. The mutant replaced the resident in 20 of 23 cases in haploids, 34 of 35 in haplodiploids and 72 of 91 in diploids, after a median of 10,000, 6,000 and 13,000 generations. All 109 cases with a resident producer frequency of at most 0.96 ended in replacement. In the other 23 that frequency was above 0.97; 7 mutants were still rising after 300,000 generations and 16 had changed by less than one part in 10,000 over the last 50,000. With complete linkage in haploids, 17 of 23 mutants replaced the resident and 2 ended in the linked polymorphism described in the text.

### Evolution of the number of founders (Fig. 3)

Adaptive walks follow the highest stable mixture by continuity, moving to *f* + 1 if B_f+1_ − B_f_ − κ > 0 at the current mixture, to *f* − 1 if B_f−1_ − B_f_ + κ > 0, and stopping otherwise or when producers are lost. Large groups: logistic σ ∈ {8, 15, 30}, *h* ∈ {0.3, 0.5, 0.7}, *c* ∈ {0.02, 0.05, 0.1}, κ ∈ {10⁻³, 10⁻⁴, 10⁻⁵}, starting from *f* = 2 where producers and non-producers coexist. Finite groups: *n* ∈ {20, 40, 50, 60, 80, 100, 150, 200}, κ = 0, starting at the first *f* at which producers and non-producers coexist, up to 300 founders (200 for *h* = 0.3). Large-group limits in Table 3 were found by bisection on *f*, with the peak of the gradient on a grid of 2,001 values of *x* refined around the maximum. Fig. 3C, D: five logistic benefits and 25 values of κ from 10^−5^ to 10^−2^, equally spaced on a logarithmic scale. Fig. 3E: *n* from 30 to 400 for three benefits, up to 1,000 founders.

### Selection along the path to collapse

Large groups; logistic σ ∈ {8, 15, 30, 60}, h ∈ {0.3, 0.5, 0.7}, c ∈ {0.02, 0.05, 0.1}. For every number of founders from the first with a stable interior mixture to the last, I computed B_f+1_ − B_f_ at the highest stable mixture: 5,030 values, of which 12 were not positive (11 at 3–9 founders with σ = 60; the other at the last step for σ = 60, h = 0.3, c = 0.1, where the walk stops one founder short of collapse).

#### Mean fitness along the path

Large groups, 2–30 founders, c ∈ {0.02, 0.05, 0.1, 0.2, 0.4}; logistic σ ∈ {4, 8, 15, 30, 60}, h ∈ {0.15, 0.3, 0.45, 0.6, 0.75, 0.9}; saturating a ∈ {0.5, 2, 5, 20}; Ricker u* ∈ {0.2, 0.4, 0.6, 0.8}, k ∈ {0.5, 1, 2, 4}. Mean fitness at the highest stable interior mixture, B_f_(x*) − cx*, was compared between f and f + 1 founders wherever both have such a mixture. It fell in 1,859 of 1,859 steps for logistic benefits (one more founder was favoured at 1,800 of them), in 323 of 323 for saturating benefits (favoured at all), and in 1,013 of 1,796 for Ricker benefits. The bound of Proposition 6 (iii) applied at 1,824 of the logistic steps and proved the fall at 1,692, and at 323 and 290 of the saturating steps. Other non-decreasing benefits (same costs and numbers of founders, following each stable mixture from f to f + 1): φ(u) = u^a^ with a ∈ {0.2, 0.35, 0.5, 0.7, 0.85} and φ(u) = 1 − (1 − u)^a^ with a ∈ {2, 4, 8}, mean fitness fell at 655 of 655 steps; 60 mixtures of two logistic benefits with random slopes, thresholds and weights, 3,197 of 3,198; 60 random non-decreasing piecewise-linear benefits with five knots, 3,775 of 3,837; φ(u) = min(u/h, 1) with six values of h, 513 of 541; sharp steps at four thresholds, 406 of 418. At the 7,173 steps of these last four kinds at which one more founder was favoured, mean fitness did not fall at 76.

Stochastic simulations of founder groups (Fig. 4A, B). A population of 50,000 haploid individuals, each with a producer allele and a number of founders f. The fitness of an individual is 1 plus the benefit of the group it founds with f − 1 others drawn at random from the population, minus c if it is a producer and minus κ(f − 1). In large groups the fraction of producers in its group is (a + K)/f, where a indicates whether it is a producer and K is binomial with f − 1 trials and probability x; in groups of n, the other n − 1 members are producers independently with that probability. Each individual of the next generation takes its producer allele from one parent and its number of founders from another, both drawn in proportion to fitness (free recombination). The number of founders mutates by ±1 with probability 0.02 and cannot fall below 1; the producer allele mutates with probability 10^−5^. Logistic benefit with σ = 15, h = 0.3, c = 0.1; initial state 5 founders and producers at 0.7; three replicates of 7,000–8,000 generations (4,500 with κ = 0.002).

##### Stochastic simulations of families (*Fig. 4C, D*)

Haploids: 20,000 individuals, each with a producer allele and a number of mates f. Each individual is a mother with f mates drawn at random from the population; the fraction of producers in her family is π = (a + K/f)/2, where a indicates whether she is a producer and K is the number of producing mates. Each individual of the next generation is the offspring of a mother drawn in proportion to 1 + φ(π) − cπ − κ(f − 1) and of one of her mates, and takes its producer allele and its number of mates independently from either parent (free recombination). Haplodiploids: 20,000 diploid queens and 20,000 haploid males. A queen mates with a number of males equal to one of her two mating-number alleles, chosen at random; π = (a/2 + K/f)/2, where a is her number of producer alleles; daughters take one maternal allele at each locus and the alleles of one of her mates, and sons one maternal allele at each locus. The number of mates mutates by ±1 with probability 0.005 per allele (minimum 1, maximum 40) and the producer allele with probability 10^−5^. Logistic benefit with σ = 15; three replicates of 10,000 generations; averages are over the last 2,000. Haplodiploids, h = 0.3, c = 0.3, from single mating: 13.7–16.1 mates and producers at 0.75 (exact condition: one more mate favoured at every number of mates; producers 0.74–0.75 with 12–20 mates). With κ = 0.001: 7.5–7.7 mates and producers at 0.76 (exact condition: the advantage of one more mate falls below κ at 7 mates, where producers are at 0.76). Haploids, h = 0.35, c = 0.7: the exact condition gives single mating stable against any number of mates, two mates unstable in both directions, and one more mate favoured from three mates on. From one mate the populations stayed at 1.4 mates (producers 0.71); from eight they reached 17–19 (producers 0.79; predicted 0.80); from four, one replicate reached 19 mates and two returned to single mating. Haploids, h = 0.3, c = 0.7: a second mate is not favoured at single mating, and nor are 3 to 15, but 20 or more are. With a mutation probability of 0.005 all three replicates left single mating and reached 17–22 mates; with 0.0005 all three stayed at it (1.04 mates). Over 34 thresholds between 0.03 and 0.69 and costs below 1, the stable mixtures of singly mated haploid mothers at which a second mate is not favoured numbered 328, 490 and 550 for σ = 15, 30 and 60; at 230, 304 and 315 of them no number of mates up to 200 was favoured, and at the others the smallest favoured number had a median of 3 or 4.

##### Asexual populations (**Fig. 6**)

Groups of 10; *f* ∈ {1, …, 12, 16, 20, 30}; mean fitness at the highest stable rest point. Logistic σ ∈ {5, 10, 20, 40}, *h* ∈ {0.2, 0.35, 0.5, 0.65, 0.8}; saturating *a* ∈ {1, 3, 10}; Ricker *u*\* ∈ {0.3, 0.5, 0.7}, *k* ∈ {1, 3}; *c* ∈ {0.02, 0.05, 0.1, 0.2, 0.3}. These are the 115 non-decreasing and 30 Ricker cases of Fig. 6D, E. Proposition 3 was also checked with 150 random non-decreasing benefits and their declining counterparts, in founder groups, beta-binomial groups and clonal mixtures.

## Data availability

Code is available from the author on request.

